# Bidirectional Phosphorylation of GSK3β Differentially Regulates Astrocyte-mediated Active and Silent Synapse Formation

**DOI:** 10.64898/2026.12.21.775910

**Authors:** Madison B Gray, Georgia Lee Albrecht, Gillian Imrie, Jordan Mar, Isabella Farhy-Tselnicker

## Abstract

Maintaining a balance between active (AMPA receptor-containing) and silent (AMPA receptor-lacking) glutamatergic synapses is crucial for central nervous system development and function, as imbalances are implicated in various disorders including autism, addiction, depression, and neurodegeneration. Astrocytes are critical regulators of synaptogenesis, producing factors such as glypicans (GPCs) and thrombospondins (TSPs) that induce formation of active and silent synapses respectively. We have previously shown that astrocytic GPC4 and TSP1 require neuronal LAR-RPTPs for this process, however, the downstream pathways driving these distinct synaptogenic programs remain poorly understood. Here, we identify Glycogen synthase kinase 3β (GSK3β) as a key neuronal mediator of active and silent synaptogenesis. GSK3β is a prominent regulator of synapse and circuit function and an attractive therapeutic target for disorders like depression and Alzheimer’s disease, yet its involvement in astrocyte-mediated synaptogenesis is largely unknown. Using a combination of phosphoproteomics, pure neuronal cultures, and *in vivo* genetic mouse models, we demonstrate that GPC4 promotes active synapse formation by increasing the activating tyrosine phosphorylation of GSK3β (pY216) likely through inhibition of LAR-RPTPδ phosphatase activity. Mice lacking GPC4 or retinal LAR-RPTPδ exhibit reduced GSK3β pY216 in the superior colliculus and display impaired visual-threat behavioral responses. Conversely, TSP1 requires GSK3β inhibition through serine phosphorylation (pS9) to induce silent synapses, as TSP1-mediated synaptogenesis is blocked in neurons overexpressing a constitutively active GSK3β S9A mutant. Notably, pharmacological inhibition of GSK3β blocks overall synaptogenesis without impacting neuronal viability, suggesting a broader role for activated GSK3β as a global synaptic regulator. Together, these findings reveal GSK3β as a molecular switch whose phosphorylation states direct the formation of active or silent synapses, providing a crucial mechanistic framework for designing GSK3β-targeted therapies that can modulate its pathological activity while preserving its synaptogenic function.

## INTRODUCTION

Synaptogenesis is a complex multi-step process involving tight regulation from both neuronal and non-neuronal cellular sources, including astrocytes^1^. An important aspect of glutamatergic synapse development is generating and maintaining a balance between postsynaptically active (AMPA receptor (AMPAR)-containing) and silent (AMPAR-lacking) synapses^2–6^. In rodents, synaptogenesis begins during the first postnatal week with the initial formation of silent synapses (postnatal days (P) 3-4), which are subsequently converted to active, or eliminated^7,8^, though some silent synapses are present also in adulthood^9^. Dysregulation of either active or silent synapses, such as abnormal formation, persistence, or premature elimination has been implicated in a wide range of neurological disorders including perturbed visual circuit maturation^9–13^, neurodevelopmental and mood disorders^7,14–17^, drug addiction^18–22^, and neurodegeneration^23,24^. It has been shown that changes to synaptic plasticity, such as long-term potentiation, can promote active synapse formation^3,4^, while some types of learning^25,26^ including exposure to drugs of abuse such as cocaine, lead to an increase in silent synapses^27^. Thus, understanding the fundamental mechanisms that drive the formation of distinct synapse types is critical for developing therapies to correct synaptic dysfunction. Yet the synapse type-specific pathways activated in neurons in response to synaptogenic cues remain poorly understood.

Astrocytes regulate both active and silent synapse formation through secreting a variety of synapse-modulating proteins^1,12,28–32^. For instance, factors like glypicans^29,33^ and chordin-like 1^12^ induce active synapses by promoting AMPAR recruitment, whereas thrombospondins^34,35^ and hevin^36^ drive the formation of structurally mature but functionally silent, AMPAR-lacking synapses. Importantly, the expression and release of these astrocytic factors is controlled by multiple mechanisms including developmental stage^13,37^, neuronal and astrocyte activity^13^, or external stimuli like drugs of abuse^21^, often presenting neurons with a complex and sometimes opposing sets of synaptogenic signals. While the molecular mechanisms underlying neuronal response to several individual astrocytic factors have been identified^38^, a thorough understanding of how neurons integrate these various signals to direct the formation of either active or silent synapses is lacking.

Previous work by us and others have shown that astrocyte-secreted proteins Glypican 4 (GPC4) and Thrombospondin 1 (TSP1), whose expression peaks during early postnatal development^1^ when active/silent synapse balance is being established, promote active and silent synapse formation respectively, via distinct mechanisms^34,39^. GPC4 upregulates neuronal pentraxin 1 (NP1) to promote dendritic clustering of GLUA1 type AMPARs^39^, while TSP signals through the postsynaptic σ2δ receptors and involves Rac1 activation^34,40^. Despite low overlap between differentially expressed genes in GPC4 vs TSP1-treated neurons, both these pathways require members of the neuronal LAR-type receptor protein tyrosine phosphatases family (LAR-RPTPs)^39^, known regulators of axon guidance and synapse formation^41,42^. LAR-RPTPσ and RPTPδ are both required for GPC4-mediated active synapses, while RPTPσ is required for TSP1-mediated silent synapse formation^39^. These findings suggest that astrocyte-induced active and silent synaptic pathways may involve distinct patterns of neuronal protein phosphorylation downstream of LAR-RPTPs. However, while extracellular ligands of LAR-RPTPs are well established^43–51^, the identity of their intracellular effectors and downstream pathways, is largely unknown.

Here we identify Glycogen synthase kinase 3β (GSK3β) as a key mediator of active and silent synapse formation. Through a combination of phosphoproteomics, *in vitro* pure neuronal cultures, and *in vivo* transgenic and knockout mouse models, we demonstrate that presynaptic activation of GSK3β through tyrosine phosphorylation (pY216) is necessary for GPC4-mediated active synapse formation. This likely occurs through inhibition of RPTPδ phosphatase activity, as pharmacologically blocking RPTPδ mimics the synaptogenic effects of GPC4. Moreover, GPC4 knockout (KO) and retinal RPTPδ conditional knockout (cKO) mice exhibit reduced activated GSK3β pY216 in the superior colliculus *in vivo* and disrupted visual-threat behavioral responses. Conversely, silent synapse formation in response to TSP1 involves GSK3β inhibition, as evident by increased levels of the serine-phosphorylated GSK3β (pS9) and the subsequent accumulation of its downstream target β-catenin in TSP1-treated neurons, and reduction of TSP1-mediated synaptogenesis in neurons overexpressing the constitutively active GSK3β S9A mutant. Importantly, we found that pharmacological inhibitors of GSK3β blocked astrocyte-mediated synaptogenesis, suggesting a critical role for active GSK3β as a global synaptic regulator. Taken together, our findings reveal a bidirectional role for GSK3β activity in promoting active or silent synapse formation and identify the necessity of its activated state for overall synaptogenesis. Given that GSK3β inhibitors are prominent therapeutic targets for disorders including depression and Alzheimer’s disease^52,53^, this work provides a crucial mechanistic framework for designing strategies that modulate its pathological activity while sparing its essential synaptogenic function.

## RESULTS

To identify the synapse-promoting neuronal effectors downstream of Glypican 4 (GPC4)-LAR-RPTPs, we performed phosphoproteomic analysis using mass spectrometry (mass spec). Pure rat retinal ganglion cell (RGC) neuronal cultures (used in our previous work to identify GPC4 mechanism of action)^39^ were treated with GPC4 or vehicle control for 20 minutes at 37°C, then lysed and subjected to sample processing for mass spec, including phosphopeptide enrichment and CID MS/MS analysis (Fig. 1A; see Methods). This analysis identified 376 unique phospho-sites (peptide cutoff for selection was: spec count >1, detected in at least 2 of the 3 RGC preps) which mapped to 194 proteins. Analysis of the phosphorylated amino acids revealed that the majority of the identified peptides were serine phosphorylated (∼80%), and to a lesser extent threonine (∼18%), and tyrosine (∼1%) (Fig. 1B), consistent with the reported abundance distribution of phosphorylated amino acids in cells^54^. Of these, the phosphorylation of 45 peptides (mapped to 36 proteins) significantly changed (either up- or downregulated) in the GPC4 treated group relative to control (Vehicle; Fig. S1A). To determine the cellular pathways associated with these proteins, we performed Gene Ontology (GO) analysis using the STRING database (DB)^55^. The analysis revealed that the top Biological Process terms included neuronal development, axon development, and cytoskeleton organization (Fig. S1B), while top Cellular Component terms included the axon, synapse, and somatodendritic compartments (Fig. S1C). Furthermore, network analysis identified significant interactions between the differentially phosphorylated proteins (PPI enrichment P value = 4.65E-29, STRING DB; Fig. S1D). Altogether, these results demonstrate that GPC4 induces phosphorylation of multiple synapse-related proteins in RGCs, further validating its previously established role in promoting synapse development^13,29,39^.

**Figure 1.**
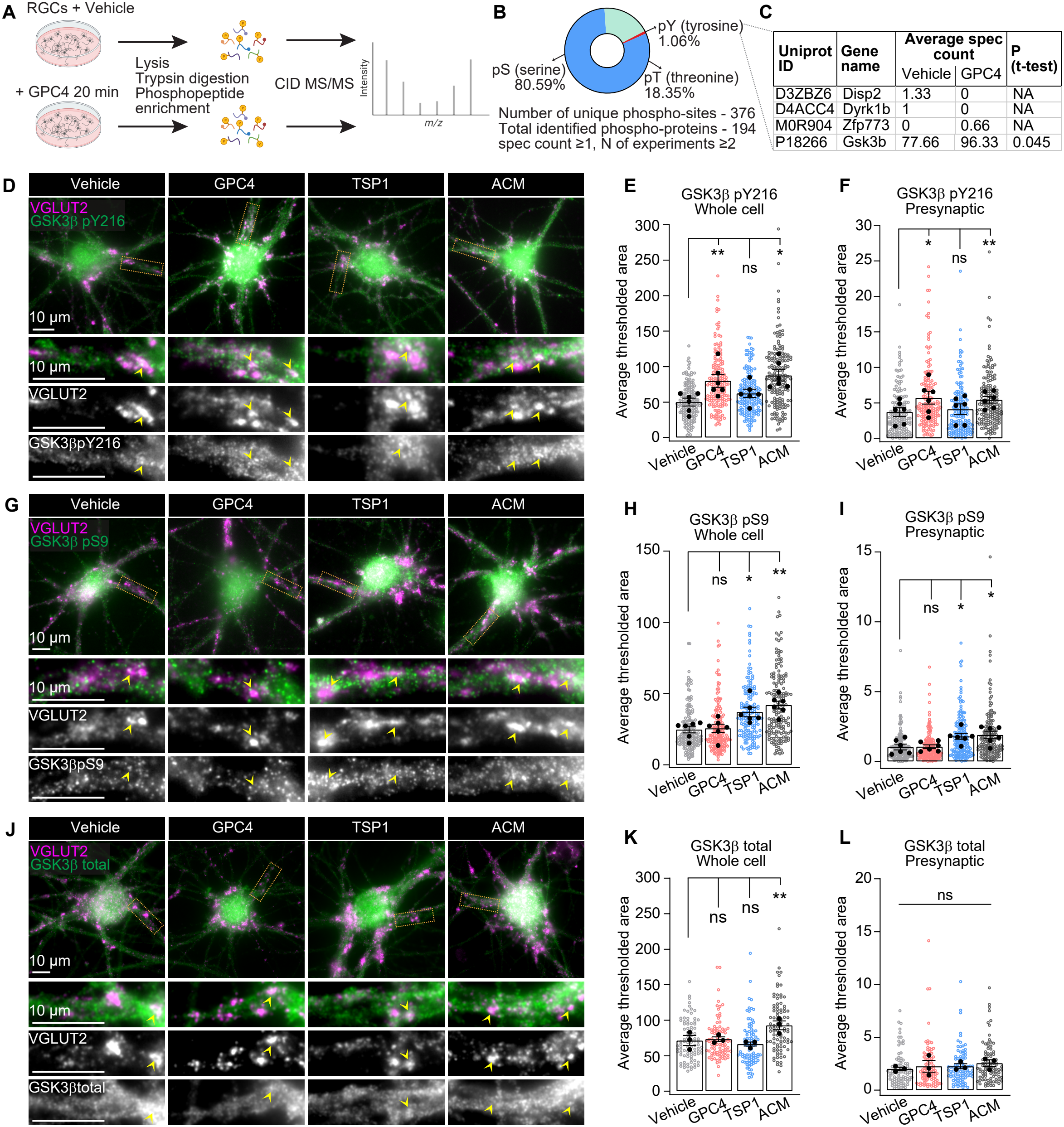
GSK3β pY216 is a candidate mediator of GPC4-induced synaptogenesis. See also Figure S1. **A.** Diagram of mass spec experiment: cultured RGCs were treated with vehicle or GPC4 for 20 minutes followed by lysis, trypsin digestion, phosphopeptide enrichment, and CID MS/MS analysis. **B.** Proportion of serine, threonine, and tyrosine phosphorylated peptides of 376 unique phosphorylated residues identified (194 total phosphoproteins; spec count ≥ 1, detected in ≥ 2 experiments). **C.** Candidate tyrosine phosphorylated peptides detected by mass spec, showing significant upregulation of GSK3β pY216 by GPC4 treatment. Number of experiments (preps) (N) N=3. Statistical analysis by t-test, P in table. **D-L.** RGC ICC analysis of changes in GSK3β phosphorylation in response to astrocytic proteins. **D.** Example RGC images immunolabeled for the presynaptic marker VGLUT2 (magenta) and GSK3β pY216 (activated; green) for each treatment group as labeled. Merged whole cell images on top, insets showing zoomed-in dendritic regions from box, merged images and individual grayscale channels are below. **E-F.** Quantification of D, showing average thresholded area of GSK3β pY216 in the soma and processes (whole cell, E) and colocalized with VGLUT2 (presynaptic, F). Increased GSK3β pY216 signal is observed in RGCs treated with GPC4 and ACM, but not TSP1. **G-I.** Example RGCs images (G) labeled for VGLUT2 (magenta) and GSK3β pS9 (inhibited; green) for each treatment group as labeled, and quantification of average thresholded area of GSK3β pS9 signal in the whole cell (H) and colocalized with VGLUT2 (I) are shown. Increased GSK3β pS9 signal is observed in RGCs treated with TSP1 and ACM, but not GPC4. **J-L.** Example images (J) and quantification of average thresholded area of GSK3β total in the whole cell (K) and colocalized with VGLUT2 (L). Total GSK3β is unaffected by GPC4 or TSP1 treatment but is increased in whole cell by ACM. Graphs show mean ± s.e.m. Black circles are individual experiments (preps), colored circles are cells color-coded by treatment group as labeled. Number of experiments (preps) (N) in D-F N=6, in G-I N=6, in J-L N=3. Scale bar = 10 µm. Yellow arrows mark example GSK3β, VGLUT2, and colocalized signal. Statistical analysis by one-way ANOVA (Mixed-effects model) with multiple comparison correction by Dunnett’s. *P<0.05, **P<0.01, ns denotes non-significant results (P>0.05).

### GSK3β is a candidate mediator of GPC4-induced synaptogenesis

Next, we sought to identify specific phosphorylated protein candidates mediating the synaptogenic effects of GPC4. Since LAR-RPTPs are tyrosine phosphatases^41^, we focused on tyrosine phosphorylated hits and selected GSK3β for further analysis due to its high abundance and the significant alteration in its tyrosine phosphorylation in the GPC4-treated group (Fig. 1C). GSK3β is a crucially important kinase with multiple regulatory roles in the brain^56^. It is present in axonal and dendritic compartments and was shown to regulate synapse development and plasticity^57–61^, though the involvement of astrocytes in this process has not been examined. GSK3β kinase activity is controlled by phosphorylation by various kinases and phosphatases, or autophosphorylation^56^. Phosphorylation on tyrosine 216 (pY216) activates it, while phosphorylation on serine 9 (pS9) inhibits its activity, even if Y216 remains phosphorylated^62–65^. Disrupting proper GSK3β activity (either overactivation or inhibition) has been shown to induce deficits in axon outgrowth, synapse formation and plasticity, and cognitive function^66–72^. Importantly, regulation of the GPC4 effector neuronal pentraxin 1 (NP1)^39^ by GSK3β has been reported^73,74^, albeit not in the context of synaptogenesis, while others show that LAR-RPTPs can modulate GSK3β phosphorylation both *in vitro* and *in vivo*^75–78^. Together, these findings strongly suggest GSK3β involvement in mediating the GPC4/LAR-RPTP signal to the effector NP1, driving active synaptogenesis.

To validate the mass spectrometry data and further investigate the synaptogenic role of GSK3β, we treated RGCs with purified GPC4, TSP1, astrocyte conditioned medium (ACM; which contains multiple astrocyte secreted proteins including GPC4 and TSP1)^29^ or Vehicle (control) for 20 minutes, and quantified GSK3β phosphorylation at its active (pY216) and inactive (pS9) sites^65^, as well as total GSK3β protein levels (total) using immunocytochemistry (ICC) (Fig. 1D-L, Fig. S1E-G). Since GSK3β is expressed in all neuronal compartments, RGCs were co-labeled for the vesicular glutamate transporter type 2 (VGLUT2) to mark presynaptic sites, where we previously showed GPC4, LAR-RPTPs, and NP1 act to promote synapse formation^39^ and where their putative modulation of GSK3β phosphorylation is expected to occur. GPC4 treatment significantly increased GSK3β pY216 signal compared to Vehicle both in the soma and processes (whole cell) and presynaptically (VGLUT2-colocalized) (Fig. 1D-F), with no change in pS9 levels (Fig. 1G-I), confirming the mass spec data. Conversely, TSP1 induced a significant increase in inhibitory GSK3β pS9 signal (Fig. 1G-I) with no change in pY216 (Fig. 1D-F). Treatment with ACM increased both pS9 and pY216 levels (Fig. 1D-I), demonstrating that the complete astrocytic secretome contains factors that can both activate and inhibit GSK3β. As expected, total GSK3ꞵ levels (Fig. 1J-L) and VGLUT2 puncta numbers (Fig. S1E-G) were largely unaffected by these short-term treatments (GSK3β data shown as mean ± s.e.m. [thresholded area µm^2^] GSK3β pY216 whole cell: Vehicle 50.01 ±5.45, GPC4 79.79 ±8.87, TSP1 62.39 ±5.81, ACM 87.66 ±7.87 Fig. 1E; GSK3β pY216 presynaptic: Vehicle 3.71 ±0.63, GPC4 5.72 ±0.89, TSP1 4.11 ±0.75, ACM 5.43 ±0.46 Fig. 1F; GSK3β pS9 whole cell: Vehicle 24.79 ±2.33, GPC4 25.76 ±2.84, TSP1 37.18 ±3.29, ACM 42.11 ±2.70 Fig. 1H; GSK3β pS9 presynaptic: Vehicle 1.04 ±0.20, GPC4 1.06 ±0.14, TSP1 1.80 ±0.20, ACM 1.91 ±0.25 Fig. 1I; GSK3β total whole cell: Vehicle 71.41 ±7.02, GPC4 73.27 ±3.28, TSP1 66.47 ±2.81, ACM 92.74 ±6.09 Fig. 1K; GSK3β total presynaptic: Vehicle 2.00 ±0.14, GPC4 2.25 ±0.55, TSP1 2.25 ±0.23, ACM 2.55 ±0.31 Fig. 1L; VGLUT2 data shown as mean ± s.e.m. [puncta number/cell] VGLUT2 from GSK3β pY216 data: Vehicle 16.15 ±1.60, GPC4 18.86 ±2.61, TSP1 17.70 ±2.13, ACM 20.11 ±3.71 Fig. S1E; VGLUT2 from GSK3β pS9 data: Vehicle 15.80 ±2.34, GPC4 17.40 ±2.43, TSP1 19.88 ±2.22, ACM 18.67 ±2.51 Fig. S1F; VGLUT2 from GSK3β total data: Vehicle 18.73 ±2.40, GPC4 19.94 ±1.05, TSP1 22.34 ±1.69, ACM 20.59 ±2.19 Fig. S1G). Taken together, these results validate our mass spectrometry data by confirming that GPC4 treatment specifically increases the activating phosphorylation of GSK3β at Y216, supporting its role as a candidate mediator of the GPC4 pathway. Moreover, the opposing, pS9-mediated inhibition by TSP1 suggests that GSK3β activity is bidirectionally regulated by distinct astrocytic cues to promote specific synapse types.

### GSK3β activity is required for GPC4-mediated NP1 secretion and astrocyte-induced synaptogenesis

GPC4-induced synaptogenesis requires the presynaptic secretion of neuronal pentraxin 1 (NP1)^39^. Since our data show that GPC4 activates GSK3β (Fig. 1), we hypothesized that its activity is necessary for GPC4-mediated NP1 release and subsequent synapse formation. We treated neurons with GPC4 for 4 hours (a time point shown in our prior work to significantly increase NP1 release^39^) together with the specific GSK3β inhibitor BIO^79^ (cells were pre-treated with BIO for 20 hours prior to GPC4 application, for full GSK3β inhibition^80,81^, see Methods), and performed a non-permeabilizing surface immunolabeling assay to quantify the extracellular, dendrite-bound NP1 (Fig. 2A). RGCs were co-labeled with CellTracker Red (see Methods) to visualize their somatodendritic compartments. GPC4 treatment significantly increased surface NP1 levels (∼86%), consistent with our previous work^39^, while this effect was strongly reduced (∼50%) in neurons co-treated with the GSK3β inhibitor BIO (1μM) (NP1 puncta number per cell shown as mean ± s.e.m. Vehicle 10.13 ±0.83, Vehicle+BIO 7.71 ±0.57, GPC4 18.92 ±1.47, GPC4+BIO 9.38 ±0.85 Fig. 2B). Since NP1 secretion is a necessary step for GPC4-induced synapse formation^39^, we next asked how GSK3β inhibition affects this process by performing ICC on RGCs treated with BIO and GPC4 for 6 days (treatment duration necessary for maximal synaptogenesis^29,39^). We used antibodies for the pre- and postsynaptic proteins Bassoon and PSD95 to quantify structural synapses as number of colocalized pre- and postsynaptic puncta^39^ (Fig. 2C-D, Fig. S2A). GPC4 treatment induced significant increase in synapse number, as expected, yet similarly to the NP1 data, this effect was blocked in neurons co-treated with BIO (∼96% decrease compared to GPC4-treated group; Fig. 2D). Surprisingly, synaptogenesis was also blocked in groups co-treated with BIO and either TSP1 or ACM, suggesting that global inhibition of GSK3ꞵ is detrimental for all astrocyte-mediated synaptogenic pathways (Synapse number (Bassoon-PSD95 colocalized puncta) per cell shown as mean ± s.e.m. Vehicle 3.68 ±0.77, Vehicle+BIO 0.41 ±0.19, GPC4 8.41 ±1.80, GPC4+BIO 0.33 ±0.12, TSP1 7.92 ±2.13, TSP1+BIO 0.39 ±0.07, ACM 7.36 ±1.75, ACM+BIO 0.23 ±0.16 Fig. 2D). This effect of GSK3β inhibition appeared to be specific to synaptic sites, as gross neuronal morphology and process outgrowth were similar across the treatment groups (Fig. S2A-B), and similarly blocked GPC4 and TSP1-mediated synaptogenesis in RGCs treated with a different GSK3β pharmacological inhibitor, CHIR99021^82^ (CHIR 2.5 μM; Fig. S2C-F) (Average synapse number (Bassoon-PSD95 colocalized) per cell shown as mean ± s.e.m. GPC4-treated experiments: Vehicle 3.63 ±0.57, Vehicle+CHIR 2.36 ±0.27, GPC4 6.63 ±0.93, GPC4+CHIR 1.67 ±0.45 Fig. S2D; TSP1-treated experiments: Vehicle 10.23 ±0.70, Vehicle+CHIR 4.66 ±0.79, TSP1 14.59 ±1.20, TSP1+CHIR 4.66 ±1.06 Fig. S2F). Furthermore, neuronal survival was unaffected by GSK3β inhibition as evident from trypan blue exclusion assay (see Methods) showing similarly low numbers of trypan blue positive (+) neurons (e.g., dead cells) in groups treated with Vehicle or ACM with and without BIO compared to the methanol-treated positive control (Fig. S2G-H) (Trypan blue positive cell count shown as mean ± s.e.m. [% trypan blue+ cells/ total cell number per ROI] Vehicle 12.26 ±1.89, Vehicle+BIO 14.23 ±3.00, ACM 18.56 ±3.46, ACM+BIO 13.93 ±1.08, Methanol (MeOH) 96.81 ±0.51 Fig. S2H).

**Figure 2.**
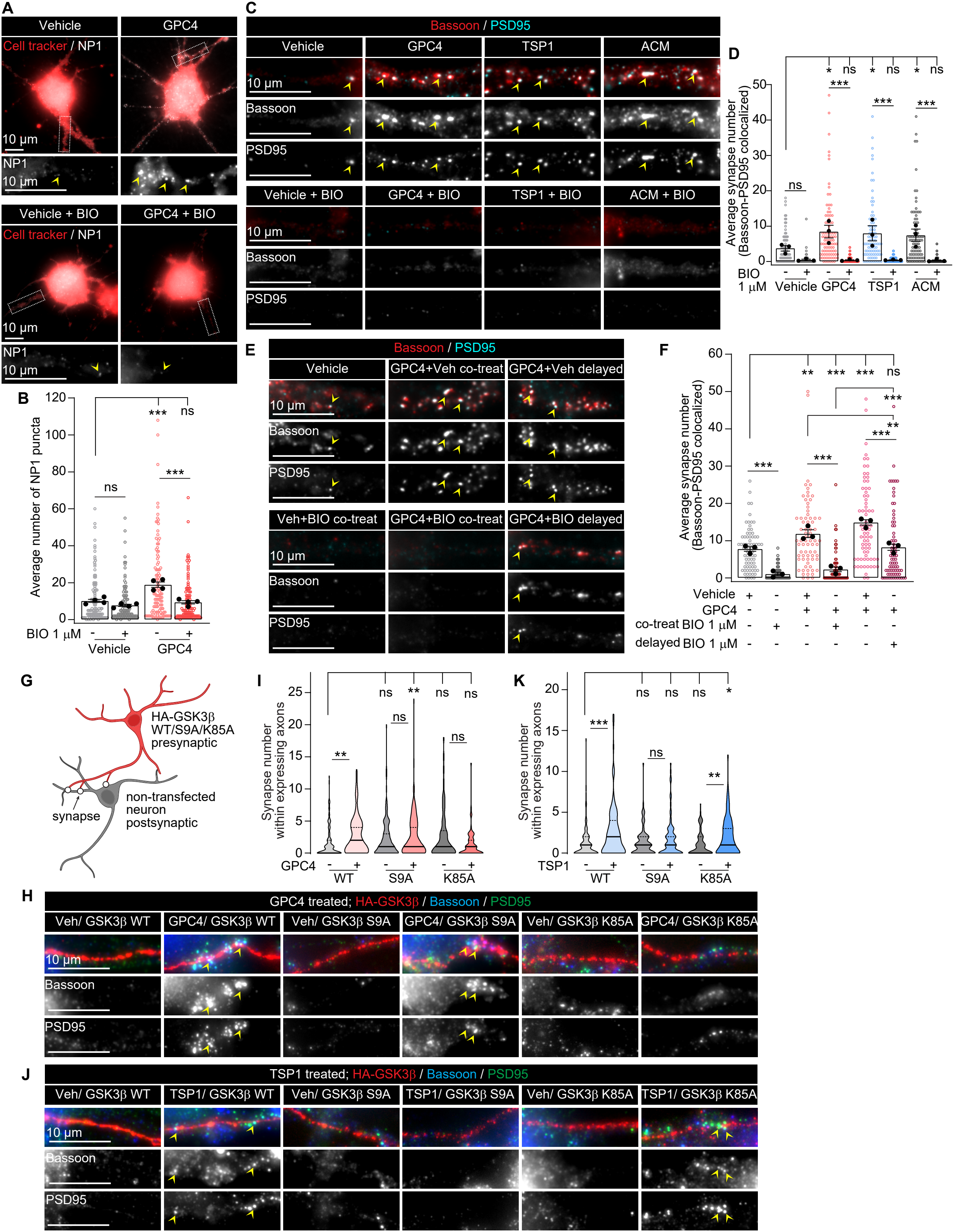
GSK3β activity is required for GPC4-mediated NP1 secretion and astrocyte-induced synaptogenesis. See also Figures S2, S3. **A-B.** GSK3β inhibition blocks GPC4-induced NP1 secretion. **A.** Example images of RGCs treated with Vehicle or GPC4 in the absence or presence of GSK3β pharmacological inhibitor BIO (1 µM) labeled for surface NP1 (white) and CellTracker Red (red) to visualize soma and processes. Merged whole cell images on top, zoomed-in dendritic region from box of NP1 channel is below. **B.** Quantification of A, showing average number of NP1 puncta under the different treatment conditions as labeled. **C-D.** GSK3β inhibition blocks astrocyte-mediated structural synapse formation. **C.** Example images of RGC processes (zoomed-in from boxed regions shown in whole cell images in Figure S2A) labeled for the presynaptic Basson (red) and postsynaptic PSD95 (cyan) in each treatment group as indicated. Merged images on top, individual channel grayscale images are below. **D.** Quantification of C, showing average synapse number (Bassoon-PSD95 colocalized) under different treatment conditions as labeled. Significantly reduced synapse number in RGCs treated with GPC4, TSP1, or ACM in the presence of GSK3β inhibitor BIO (1 µM). **E-F.** GSK3β activity is important for nascent synapse formation. **E.** Example images of RGC processes labeled for Bassoon (red) and PSD95 (cyan) under the different treatments as indicated. Merged images on top, individual channels grayscale images are below. **F.** Quantification of E, showing average synapse number (Bassoon-PSD95 colocalized) as labeled. RGCs co-treated with GPC4+BIO show significantly fewer synapses than when BIO is added 3 days after GPC4 (delayed). **G-K.** Presynaptic GSK3β activation is necessary for GPC4-mediated but not TSP1-mediated synapse formation. **G.** Schematic of experimental setup. Analysis of synaptic contacts formed between axons expressing each of the HA-GSK3β plasmids (WT, S9A, K85A) and non-expressing (native) dendrites. **H-I.** Example images of RGC processes (H) (zoomed-in from boxed regions shown in whole cell images in Figure S3A) expressing HA-tagged GSK3β plasmids (red; WT, S9A, K85A) as labeled, Bassoon (blue), and PSD95 (green), and quantification showing synapse numbers (Bassoon-PSD95 colocalized) within expressing axons in response to GPC4 (+) or Vehicle (-) treatment. GPC4-mediated synapse formation is blocked when presynaptic neurons express the constitutively inactive GSK3β K85A mutant. **J-K.** Same as H-I, but for TSP1-treated neurons. TSP1-mediated synapse formation is blocked when presynaptic neurons express the constitutively active GSK3β S9A mutant. In **B, D, F,** graphs show mean ± s.e.m. Black circles are individual experiments (preps), colored circles are cells color-coded by treatment as labeled. In **I, K,** violin plots show median with 25-75 quartiles. Yellow arrows mark examples of NP1, Bassoon, PSD95, or synaptic puncta (Bassoon-PSD95 colocalized). Scale bar = 10 µm. Number of experiments (preps) (N) in B N=4, in D, F N=3. In I, K N=65-112 (I), N=77-99 (K) cells/group across 5-6 preps. Statistical analysis by two-way ANOVA with multiple comparison correction by the two-stage linear step-up procedure of Benjamini, Kriger and Yekutieli, examining the effects of inhibitor/mutant plasmid and astrocytic protein treatment. *P<0.05, **P<0.01, ***P<0.001, ns denotes non-significant results (P>0.05).

To determine if this GSK3β-dependent effect on synaptogenesis extends to other brain regions, we repeated these pharmacological treatment experiments using pure cortical neuronal cultures^83,84^. We treated cortical neurons with GPC4, TSP1, or ACM with or without the GSK3β inhibitor BIO (as in Fig. 2C-D) and quantified structural excitatory synapses by immunostaining for the pre- and postsynaptic markers Bassoon and PSD95 (Fig. S2I-J). Consistent with our findings in RGCs (Fig. 2D) and previous studies^34,83,84^, all treatments induced a robust increase in synapse number, and this effect was significantly blunted by co-application of BIO (∼40-60% decrease compared to non-BIO treated groups; Fig. S2J). These results demonstrate that the requirement for GSK3β activity in astrocyte-mediated synaptogenesis is conserved across distinct neuronal types (Average synapse number (Bassoon-PSD95 colocalized puncta) per cell shown as mean ± s.e.m. Vehicle 13.72 ±3.37, Vehicle+BIO 8.61 ±2.26, GPC4 22.54 ±5.30, GPC4+BIO 8.88 ±3.31, TSP1 18.46 ±4.87, TSP1+BIO 9.46 ±3.87, ACM 19.22 ±6.20, ACM+BIO 10.86 ±3.17 Fig. S2J).

Synaptogenesis is a dynamic process governed by an equilibrium between synapse formation and elimination, while synaptogenic proteins such as GPC4 shift this balance to produce a net increase in synapse numbers^85^. To determine whether GSK3β activity is necessary for synapse initiation or for the subsequent maintenance of established synapses we treated RGCs with GPC4, and either co-applied the GSK3β inhibitor BIO for 6 days or added BIO after an initial three-day period of GPC4-induced synaptogenesis and performed ICC to analyze structural synapse numbers (Bassoon-PSD95 colocalization) (Fig. 2E-F). Co-treatment of RGCs with GPC4 and BIO blocked GPC4-mediated synaptogenesis (∼80% Fig. 2F), as expected (Fig. 2C-D). However, when BIO was added after synapses had begun to form (delayed), the reduction in synapse number was more modest (∼44%), and remained significantly higher than the 6-day GPC4+BIO co-treated group (Synapse number (Bassoon-PSD95 colocalized) per cell shown as mean ± s.e.m. Vehicle 7.75 ±0.63, Vehicle+BIO 1.03 ±0.47, co-treatment: GPC4 11.85 ±1.06, GPC4+BIO 2.27 ±0.61, delayed BIO treatment: GPC4 14.90 ±0.73, GPC4+BIO 8.23 ±0.81 Fig. 2F). These results suggest that GSK3β activity is specifically important for nascent synapse formation.

### Presynaptic GSK3β activation is necessary for GPC4-mediated but not TSP1-mediated synapse formation

GPC4 acts on presynaptic neurons through LAR-RPTP-NP1 pathway to induce GLUA1 AMPAR postsynaptic clustering and synapse formation^39^. If GSK3β is a downstream mediator in this pathway, its presynaptic but not postsynaptic activation should be required. However, we observed that global GSK3β inhibition, which affects its activity in all neuronal compartments, blocks synaptogenesis (Fig. 2D, F, S2D, S2J), suggesting a broader role. Thus, to isolate its specific role in GPC4/TSP1-mediated presynaptic pathways, it is important to be able to locally manipulate its activity. For this, we overexpressed mutant cDNA constructs of GSK3β in RGCs including a constitutively active mutant (S9A)^86^, a kinase-dead (constitutively inactive) mutant (K85A)^64^, and a wild-type (WT)^87^ control. This overexpression approach creates a mixed population of expressing and non-expressing neurons on each coverslip, enabling us to compare synapses formed between non-expressing (native) neurons and those where GSK3β activity is manipulated only presynaptically (e.g., in the axon of an expressing neuron; Fig. 2G) or postsynaptically (e.g., in the dendrites of an expressing neuron; Fig. S3B). To avoid potential toxicity caused by global disruption of GSK3β activity (beyond synapse formation), cDNA constructs were overexpressed while preserving the endogenous GSK3β levels. Transfected cultures were treated with GPC4, TSP1, or Vehicle for 6 days, followed by ICC to label the different GSK3β mutants (using antibody for their HA tag), together with the presynaptic marker Bassoon and the postsynaptic marker PSD95 to quantify structural synapses. All three plasmids (WT, S9A, and K85A) showed detectable expression in the soma, dendrites (Fig. S3C, E), and axons (Fig. 2H, J, Fig. S3A), as evident by the HA signal.

To examine the impact of the presynaptic GSK3β activity state on GPC4-mediated synaptogenesis, we quantified synapses (Bassoon-PSD95 colocalized) formed by HA-positive axons onto non-expressing dendrites (Fig. 2H-I, Fig. S3A). GPC4 treatment significantly increased synapse numbers from axons expressing either WT GSK3β or the constitutively active S9A mutant, relative to WT-expressing, vehicle-treated controls (Fig. 2H-I). However, the synaptogenic effect of GPC4 was blocked in axons expressing the kinase-dead K85A mutant (Fig. 2H-I) (Synapse number (Bassoon-PSD95 colocalized) co-located within HA-positive axons shown as median with [25-75 quartiles] GSK3β WT+Vehicle 0 [0-2], GSK3β WT+GPC4 2 [0-4], GSK3β S9A+Vehicle 1 [0-3], GSK3β S9A+GPC4 1 [0-4], GSK3β K85A+Vehicle 1 [0-3.5], GSK3β K85A+GPC4 1 [0-2] Fig. 2I). These results demonstrate that active presynaptic GSK3β is required for GPC4-mediated synapse formation. Conversely, TSP1 treatment promoted synaptogenesis in axons expressing the WT GSK3β or the kinase-dead K85A mutant, but not in those expressing the constitutively active S9A mutant (Fig. 2J-K), suggesting that TSP1-mediated synaptogenesis involves presynaptic inhibition of GSK3β (Synapse number (Bassoon-PSD95 colocalized) co-located within HA-positive axons shown as median with [25-75 quartiles] GSK3β WT+Vehicle 1 [0-2], GSK3β WT+TSP1 2 [0-4], GSK3β S9A+Vehicle 1 [0-2], GSK3β S9A+TSP1 1 [0-2], GSK3β K85A+Vehicle 0 [0-2], GSK3β K85A+TSP1 1 [0-3] Fig. 2K).

Next, to examine the role of postsynaptic GSK3β activity, we quantified synapses formed between non-expressing axons and HA-positive dendrites (Fig. S3B). GPC4 treatment significantly increased synapse numbers compared to WT GSK3β-expressing vehicle-treated controls, regardless of which GSK3β mutant construct was expressed postsynaptically (Fig. S3C-D) (Synapse number (Bassoon-PSD95 colocalized) co-located within HA-positive dendrites shown as median with [25-75 quartiles] GSK3β WT+Vehicle 1 [0-3.75], GSK3β WT+GPC4 3 [1-6], GSK3β S9A+Vehicle 1 [0-5], GSK3β S9A+GPC4 2 [1-7], GSK3β K85A+Vehicle 1 [0-4.5], GSK3β K85A+GPC4 2 [0-5] Fig. S3D). On the other hand, TSP1 treatment failed to induce significant synaptogenesis in neurons expressing either the S9A or K85A mutants, though a trend for increased synapse number in the K85A group was observed (Fig. S3E-F) (Synapse number (Bassoon-PSD95 colocalized) co-located within HA-positive dendrites shown as median with [25-75 quartiles] GSK3β WT+Vehicle 0 [0-2], GSK3β WT+TSP1 2 [1-6.75], GSK3β S9A+Vehicle 1.5 [0-3.75], GSK3β S9A+TSP1 1 [0-5], GSK3β K85A+Vehicle 1 [0-3], GSK3β K85A+TSP1 2 [0-4] Fig. S3F). These findings demonstrate that while GPC4 requires presynaptic activation of GSK3β for active synapse formation, TSP1-mediated silent synaptogenesis requires presynaptic (and possibly also postsynaptic) GSK3β inhibition.

To confirm the mechanistic link between TSP1 and GSK3β inhibition, we quantified cellular levels of β-catenin, a well-established GSK3β substrate^88^. Under basal conditions, active GSK3β phosphorylates β-catenin to mark it for degradation, while activation of signaling cascades such as the Wnt pathway, promote GSK3β inhibition and consequently, stabilization and cellular accumulation of β-catenin^89^. Treatment of RGCs with the GSK3β inhibitor CHIR99021 (an agonist of the Wnt pathway^90^) for 24 hours resulted in a significant increase in β-catenin levels (∼36%), confirming the functionality of this pathway in RGCs (Fig. S3G-H).

Importantly, TSP1 treatment induced a comparable increase in β-catenin signal, providing further support for its role in promoting GSK3β inhibition. (Data shown as mean ± s.e.m. [thresholded area µm^2^] Vehicle 21.27 ±4.33, CHIR 28.99 ±3.94 TSP1, 29.22 ±3.76 Fig. S3H). Collectively, these results demonstrate that GSK3β activity is differentially required for distinct synaptogenic pathways: GPC4-mediated active synaptogenesis involves presynaptic GSK3β activation, whereas TSP1-mediated silent synaptogenesis requires its presynaptic inhibition. These data also highlight the importance of local (Fig. 2G-K, S3A-F) versus global (Fig. 2C-F, S2) manipulation of GSK3β activity, as the latter can mask potential opposing neuronal compartment-specific effects.

### LAR-RPTPs phosphatase activity mediates GPC4/TSP1-GSK3β-induced synaptogenesis

Next, we investigated the mechanistic role of LAR-RPTPs in GPC4 and TSP1-mediated synaptogenesis. Since GPC4 signaling leads to GSK3β activation (increased pY216 levels), this suggests that GPC4 would inhibit LAR-RPTPs phosphatase activity. Indeed, it was shown that proteins of the heparan sulphate proteoglycan (HSPG) family which includes GPC4, can bind and cluster LAR-RPTPs causing inhibition of their phosphatase activity^91–93^, while LAR-RPTPs can dephosphorylate GSK3β^75^, providing support to this hypothesis. We postulated that inhibiting RPTPδ phosphatase activity (which we previously identified to be specifically required for GPC4-mediated synaptogenesis^39^) would bypass GPC4, activating GSK3β and driving synapse formation. To test this, we utilized a pharmacological LAR-RPTPs inhibitor, 7-butoxy illudalic acid analog (7-BIA)^94,95^. 7-BIA inhibits RPTPδ at low concentrations (IC50 1-3 μM), and also RPTPσ at higher concentrations (∼40 μM)^94^, allowing us to selectively target each family member to determine their specific roles. We treated RGCs with 5 μM 7-BIA (to inhibit RPTPδ) or vehicle control, and either with or without GPC4 for 6 days, then quantified effects on GSK3β tyrosine phosphorylation (pY216), NP1 surface expression, and structural synapse numbers (Fig. 3A-G). 7-BIA application was sufficient to significantly increase GSK3β pY216 levels both in the whole cell and presynaptic sites (∼40-60% compared to Vehicle; VGLUT2-colocalized, as in Fig. 1) (Fig. 3A-C, Fig. S4A), comparably to the GPC4 treatment group (∼60-80%) confirming our prediction (Data shown as mean ± s.e.m. GSK3β pY216 signal [thresholded area μm^2^] GSK3β pY216 whole cell: Vehicle 36.05 ±4.00, 7-BIA 55.91 ±2.53, GPC4 66.06 ±6.02, GPC4+7-BIA 57.37 ±8.64 Fig. 3B; GSK3β pY216 presynaptic: Vehicle 3.22 ±0.67, 7-BIA 4.48 ±0.96, GPC4 5.26 ±0.83, GPC4+7-BIA 4.49 ±1.08 Fig. 3C; VGLUT2 puncta number: Vehicle 19.42 ±1.63, 7-BIA 21.49 ±1.29, GPC4 24.90 ±1.90, GPC4+7-BIA 21.93 ±1.51 Fig. S4A).

**Figure 3.**
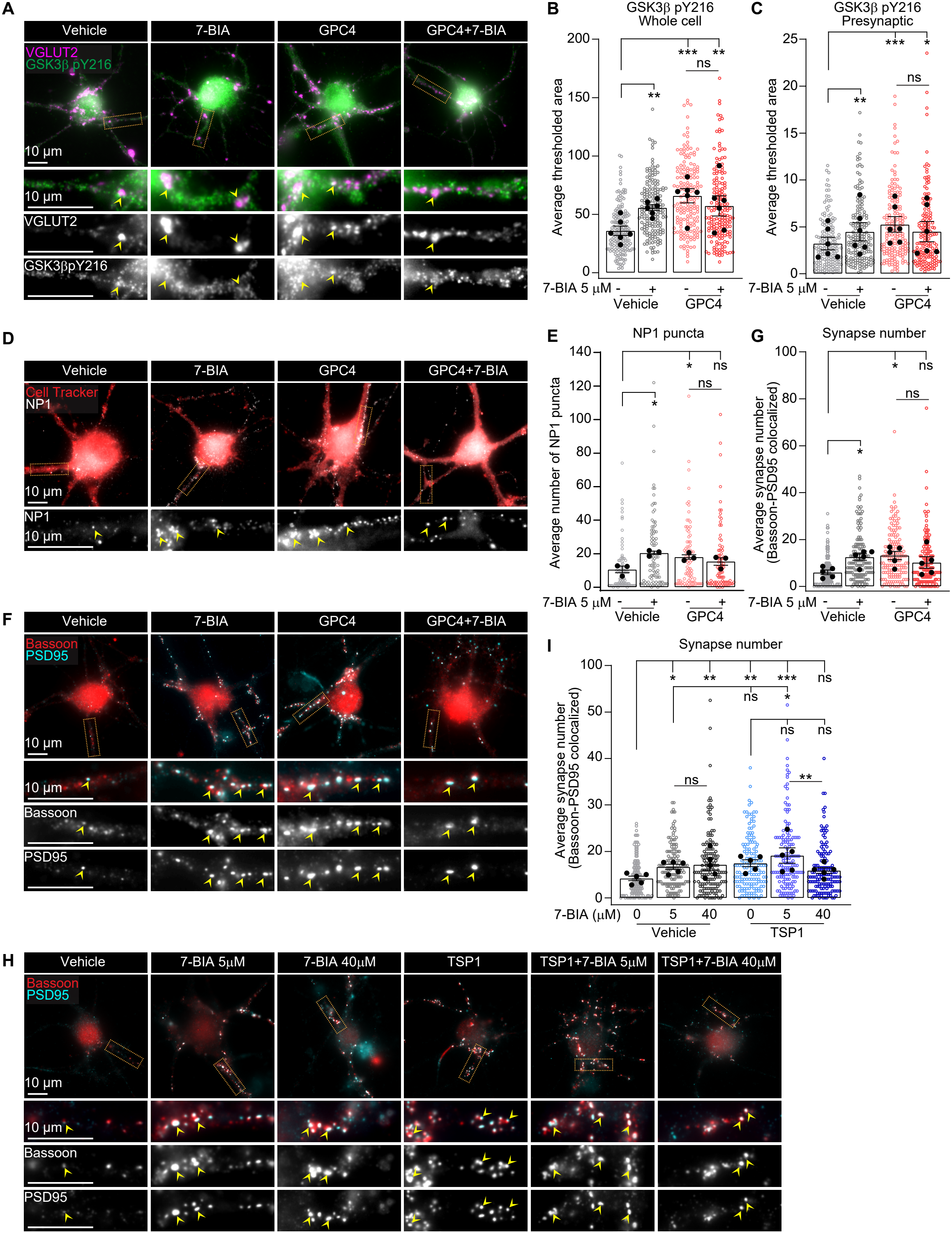
LAR-RPTPs phosphatase activity mediates GPC4/TSP1-GSK3β-induced synaptogenesis. See also Figure S4A. **A-G.** RPTPδ inhibition with pharmacological phosphatase inhibitor 7BIA (5µM) increased GSK3β pY216 levels, surface NP1, and synapse number, with no additive effect observed in GPC4 co-treated groups. **A-C.** RPTPδ inhibition increases GSK3β pY216 levels. **A.** Example images of RGCs labeled for presynaptic VGLUT2 (magenta) and GSK3β pY216 (green). Whole cell merged images on top, zoomed-in process regions from box, merged and grayscale single channel images are below. **B-C.** Quantification of A, showing average thresholded area of GSK3β pY216 signal in whole cell (B) and colocalized with VGLUT2 (C) under the different treatment conditions as labeled. **D-E.** RPTPδ inhibition increases NP1 secretion. **D.** Example RGC images labeled for surface NP1 (white) and CellTracker Red (red) to visualize soma and processes. Merged whole cell images on top, zoomed-in process regions from box showing NP1 channel below. **E.** Quantification of D, average number of NP1 puncta under the different treatment conditions as labeled. **F-G.** RPTPδ inhibition increases synapse formation. **F.** Example images of RGCs labeled for Bassoon (red) and PSD95 (cyan). Whole cell merged images on top, zoomed-in process regions from box, merged and single channel grayscale images below. **G.** Quantification of F, showing average synapse number (Bassoon-PSD95 colocalized) under the different treatment conditions as labeled. **H-I.** Inhibition of RPTPσ phosphatase activity dampens TSP1-induced synapse formation. **H.** Example RGCs images labeled for Bassoon (red) and PSD95 (cyan), whole cell merged images on top, zoomed-in regions from box, merged and grayscale single channel images below. **I.** Quantification of H, showing average synapse number (Bassoon-PSD95 colocalized) under the different treatment conditions as labeled. Treatment of RGCs with 7-BIA increased synapse number, with an additive effect observed in TSP1 co-treated groups at 5 µM but not 40 µM 7-BIA. Graphs show mean ± s.e.m. Black circles are individual experiments (preps), colored circles are cells color-coded by treatment as labeled. Number of experiments (preps) (N) in B-C N=6, in E N=3, in G, I N=5. Scale bar = 10 µm. Yellow arrows mark example VGLUT2, GSK3β pY216, NP1, Bassoon, PSD95, or synapses (Bassoon-PSD95 colocalized) puncta. Statistical analysis by two-way ANOVA (Mixed effects model) with multiple comparison correction by the two-stage linear step-up procedure of Benjamini, Kriger and Yekutieli examining the effects of inhibitor and astrocytic protein treatment. *P<0.05, **P<0.01, ***P<0.001, ns denotes non-significant results (P>0.05).

Similar effects were observed when we analyzed extracellular NP1 (70-90% increase in either 7-BIA or GPC4-treated groups compared to Vehicle; Fig. 3D-E) (NP1 puncta number shown as mean ± s.e.m. Vehicle 10.58 ±1.97, 7-BIA 20.48 ±1.00, GPC4 18.02 ±1.36, GPC4+7-BIA 15.32 ±2.23 Fig. 3E), and synapse numbers (Basson-PSD95 colocalized) (∼2-fold; Fig. 3F-G) (Data shown as mean ± s.e.m. Vehicle 6.02 ±0.98, 7-BIA 12.59 ±1.41, GPC4 13.22 ±1.77, GPC4+7-BIA 10.25 ±2.47 Fig. 3G). Importantly, co-treatment with 7-BIA and GPC4 did not produce a synergistic effect on GSK3β pY216 levels, NP1 release, or structural synapse formation, with the combined effect either similar to or lower than the effect of each factor alone (Fig. 3B, C, E, G), suggesting that GPC4 and RPTPδ inhibition converge on the same synaptogenic pathway.

To test the role of LAR-RPTPs in TSP1-mediated synaptogenesis, we treated RGCs with either low 7-BIA concentration (5 µM) to inhibit RPTPδ alone (which we have shown to be dispensable for TSP1-mediated synaptogenesis^39^) or a high concentration (40 µM) to also inhibit RPTPσ (which we identified to be required for this pathway^39^), with and without TSP1, and quantified structural synapse numbers (Fig. 3H-I). As expected, 7-BIA alone promoted synapse formation at both 5 µM and 40 µM concentrations (∼60-70% compared to Vehicle without 7BIA; Fig. 3I).

When combined with TSP1, the RPTPδ-specific dose (5 µM) produced higher synapse numbers than either TSP1 or the 5 µM 7-BIA treated groups (∼22-36%, significantly different compared to 5 µM 7-BIA treated group; Fig. 3I), suggesting additive effects. However, when TSP1 was combined with the high (40 µM) dose, its synaptogenic effect was blunted, resulting in fewer synapses than those observed with either TSP1 alone or the TSP1+5 µM 7-BIA condition (∼20% decrease, statistically significant compared to TSP1+5 µM 7-BIA group) (Synapse number (Bassoon-PSD95 colocalized) per cell shown as mean ± s.e.m. Vehicle 8.48 ±0.98, 7-BIA 5 μM 13.45 ±1.15, 7-BIA 40 μM 14.42 ±2.46, TSP1 14.98 ±1.48, TSP1+7-BIA 5 μM 18.34 ±3.31, TSP1+7-BIA 40 μM 11.87 ±1.21 Fig. 3I). These results suggest that TSP1-mediated synapse formation involves RPTPσ phosphatase activity.

### Active GSK3β levels are reduced in the superior colliculus of mice lacking GPC4 or retinal RPTPδ

To determine if the observed GPC4-mediated regulation of GSK3β also occurs *in vivo*, we analyzed tissue from our previously validated global GPC4 knockout (GPC4 KO) and retinal RPTPδ conditional knockout (RPTPδ cKO) mice^29,39^. Embryonic knockout was necessary to achieve protein depletion in the early postnatal stages (P3-7), a timeframe that is difficult to target with methods such as tamoxifen induction or AAV-mediated deletion. Our analysis focused on the superior colliculus (SC), which received direct postsynaptic input from RGC neurons (in superficial layers, sSC) and where we previously identified reduced GLUA1 and structural synapse number, and increased NP1 retention within presynaptic sites^39^. To assess active GSK3β levels *in vivo*, we performed immunohistochemistry (IHC) on postnatal day 7 (P7) sSC sections from GPC4 KO, and RPTPδ cKO (PTPRD f/f;cre) mice (and respective controls WT/ PTPRD f/f). Sections were co-stained for active GSK3β (pY216) and the RGC presynaptic marker VGLUT2 (Fig. 4A-H). In the GPC4 KO sSC, we observed a significant reduction in GSK3β pY216 puncta (∼30-40%), both total (within imaged region) and colocalized with VGLUT2-positive presynaptic RGC terminals (Fig. 4A, C-D) (Data shown as mean ± s.e.m. [puncta number per mm^3^] GSK3β pY216 total: WT 6.32E+07 ±1.17E+07, KO 4.30E+07 ±5.69E+06 Fig. 4C; GSK3β pY216-VGLUT2 colocalized: WT 6.28E+06 ±1.01E+06, KO 3.59E+06 ±4.24E+05 Fig. 4D). For the RPTPδ cKO mice, a significant decrease in GSK3β pY216 puncta was observed only within presynaptic terminals (∼20%), consistent with the selective deletion of RPTPδ from retinal cells (Fig. 4E, G-H) (Data shown as mean ± s.e.m. [puncta number per mm^3^] GSK3β pY216 total: PTPRD f/f 8.30E+07 ±3.99E+06, PTPRD f/f;cre 7.59E+07 ±3.12E+06 Fig. 4G; GSK3β pY216-VGLUT2 colocalized: PTPRD f/f 8.74E+06 ±3.90E+05, PTPRD f/f;cre 7.13E+06 ±4.14E+05 Fig. 4H). VGLUT2 levels were not significantly different between genotypes, consistent with our previous work^39^ (Fig. 4B, F) (Data shown as mean ± s.e.m. [puncta number per mm^3^] GPC4 KO line: WT 3.34E+07 ±1.95E+06, GPC4 KO 3.23E+07 ±2.12E+06 Fig. 4B; RPTPδ cKO line: PTPRD f/f 3.68E+07 ±1.74E+06, PTPRD f/f;cre 3.42E+07 ±1.33E+06 Fig. 4F).

**Figure 4.**
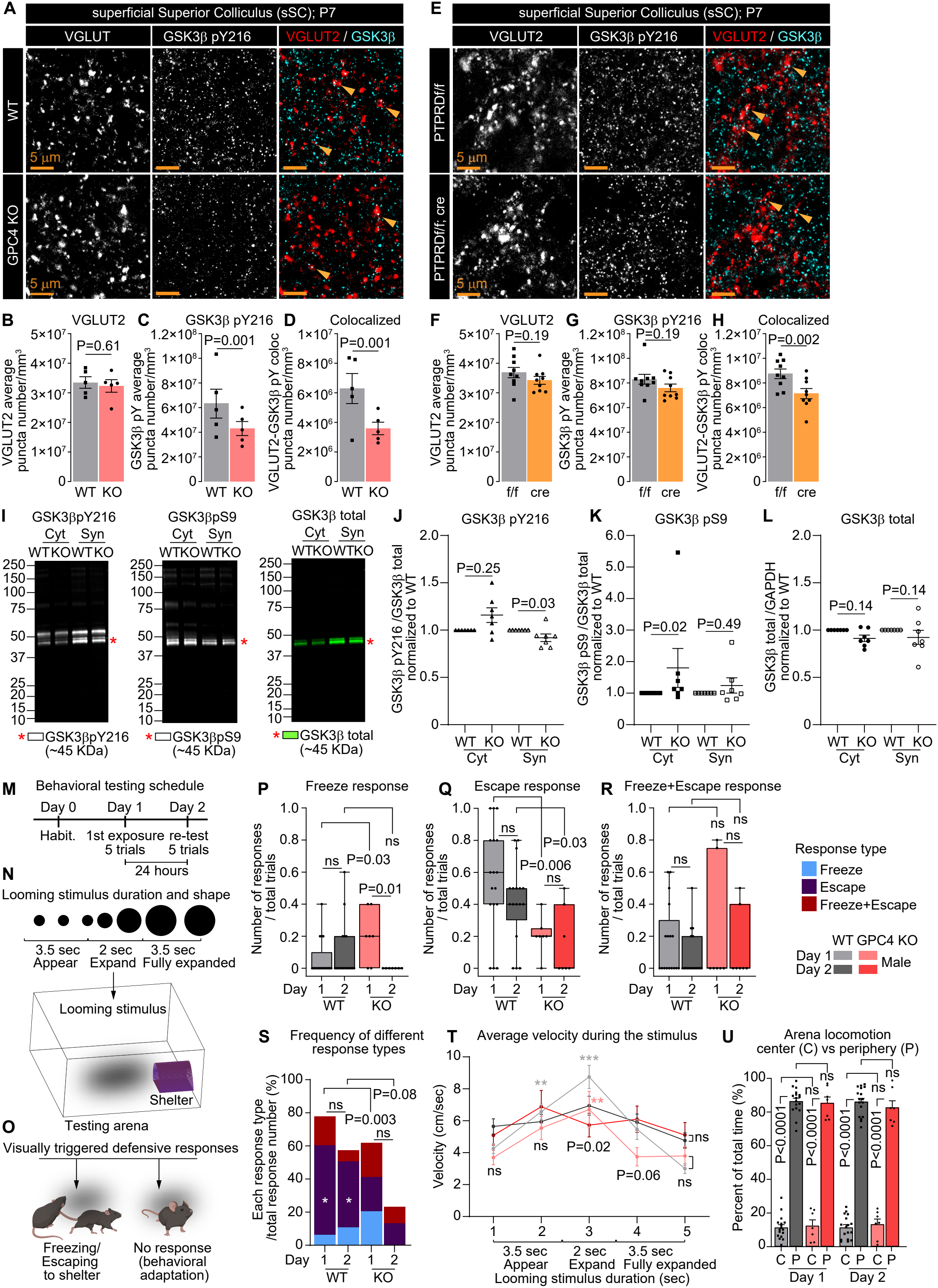
*In vivo* alterations in GSK3β pY216 levels and visual-threat behavioral responses in GPC4 KO and RPTPδ cKO mice. See also Figures S4, S5. **A-D.** GSK3β pY216 is reduced in GPC4 KO superficial superior colliculus (sSC) at P7. **A.** Example IHC images of GSK3β pY216 (cyan) and VGLUT2 (red) to mark RGC projections to the sSC in GPC4 WT (top) and KO (bottom) mice. Single channel grayscale images on the left, merged images on the right. **B-D.** Quantification of A, showing puncta number/mm^3^ of VGLUT2 (B), GSK3β pY216 (C), and presynaptic GSK3β pY216 (D, VGLUT2-colocalized). **E-H.** GSK3β pY216 is reduced in RPTPδ retinal conditional knockout mice (PTPRD f/f;cre) sSC at P7. **E.** Example IHC images of GSK3β pY216 (cyan) and VGLUT2 (red) in PTPRD f/f (WT; top) and PTPRD f/f;cre (cKO; bottom). Single channel grayscale images on the left, merged images on the right. **F-H.** Quantification of E, showing puncta number/mm^3^ of VGLUT2 (F), GSK3β pY216 (G), and presynaptic GSK3β pY216 (H, VGLUT2-colocalized). GSK3β pY216 levels are significantly reduced only in the presynaptic sites of PTPRD f/f;cre mice. Graphs show mean ± s.e.m. Data points above each bar are average signal in each mouse. Number of mice/group (N) in B-D N=5, in F-H N=9. Scale bar = 5 μm. Yellow arrowheads mark representative GSK3β pY216-VGLUT2 colocalized puncta. Statistical analysis by t-test, P on each graph. **I-L.** GSK3β phosphorylation is dysregulated in synaptosomes isolated from GPC4 KO mice SC at P7. **I.** Example western blot (WB) images showing GSK3β pY216 (white left), GSK3β pS9 (white, middle), and GSK3β total (green, right) bands (∼45 KDa; marked with red asterisk) in cytosolic (Cyt) and synaptosome (Syn) fractions in GPC4 WT and KO SC as labeled. **J-L.** Quantification of I, showing phosphorylated (pY216/ pS9) GSK3β signal normalized to GSK3β total (J, K) and GSK3β total signal normalized to GAPDH loading control (L) represented as fold change of WT. Significantly reduced levels of GSK3β pY216 in the synaptosome (Syn) fraction, and significantly increased GSK3β pS9 levels in the cytosol (Cyt) are observed in GPC4 KO SC. Graphs show mean ± s.e.m., data points are individual experiments (synaptosome isolation preps) in the different genotypes and cellular compartments as labeled. Number of experiments (preps) N=7. Statistical analysis by Kruskal-Wallis test with multiple comparison correction by the two-stage linear step-up procedure of Benjamini, Kriger and Yekutieli, P on each graph. **M-U.** Disrupted behavioral responses to a visual looming threat in GPC4 KO mice at P30. **M.** Diagram of behavioral testing schedule consisting of a habituation day (Day 0) and two testing days (Day1, Day2) occurring 24 hours apart. On Day1 mice are naïve to the looming stimulus and retested on Day2 to quantify behavioral adaptation. **N.** Schematic of the looming stimulus shape and duration (top) and its projection onto the testing arena (bottom). **O.** Types of visually triggered defensive responses to the looming stimulus quantified in the experiment including Freeze, Escape, Freeze+Escape, or No response (see Methods). **P-R.** Average responses Freeze (P), Escape (Q), and Freeze+Escape (R) per testing day and genotype. GPC4 KO mice exhibit increased Freeze responses, reduced Escape responses and no change in Freeze+Escape responses compared to WT controls. Reduced responses on Day2 (statistically significant for Freeze response KO group) indicate behavioral adaptation. Graphs show box with range, line is median, black circles are average responses of individual mice. Statistical analysis by two-way-ANOVA with multiple comparison correction by the two-stage linear step-up procedure of Benjamini, Kriger and Yekutieli examining the effects of testing day and genotype; P on graph, ns denotes non-significant results (P>0.05). **S.** Frequency of different response types represented as percentage of each response type out of total responses per day in each group as labeled. Statistical analysis by chi-square goodness of fit test. Asterisks within columns represents significant difference between response type proportions within each group (P<0.05), P on graphs is comparisons between genotypes/ testing days. Escape is the most frequent response in WT mice on both testing days, while KO mice did not show significant preference for specific response type. **T.** Changes in average velocity across the stimulus phases for each genotype and testing day. Increased velocity in stage 3 in WT is significantly higher than KO group, corresponding to reduced Escape and increased Freeze responses in KO mice. Velocity across stimulus stages is unaltered on Day 2 in both genotypes. Line graphs show an average of the velocities across stimulus phases in genotypes and testing days. Number of responses (N) WT D1 N=81, D2 N=75; GPC4 KO D1 N=34, D2 N=30. **U.** Analysis of time spent in center vs periphery of the arena showing significantly higher localization preference for both genotypes to periphery over the center. Graph shows mean ± s.e.m; black circles are individual mouse data. Statistical analysis by two-way-ANOVA with multiple comparison correction by the two-stage linear step-up procedure of Benjamini, Kriger and Yekutieli. In T, examining the effect of stimulus phase and genotype; in U examining the effects of arena localization (C – center, P – periphery) and genotype within each testing day. In T, **P<0.01, ***P<0.001 comparing between stimulus phases within each genotype, P on graph comparing between genotypes within each stimulus phase. In U, P on graph. ns denotes non-significant results (P>0.05). In M-U, number of mice (N) WT=17, KO N=7.

To further investigate the developmental trajectory and synaptic localization of both activated and inhibited phosphorylated states of GSK3β in WT mice, and the impact of GPC4 removal, we generated crude synaptosomes from WT SC tissue at P3 (initiation of silent synapse formation) and P7 (initiation of active synapse formation)^96^ and used western blot (WB) to analyze GSK3β protein levels (pS9, pY216, and total; Fig. S4D). Synapse fraction enrichment of our preps was confirmed by WB showing significantly higher levels of the presynaptic protein VGLUT2 in the synaptosomal fraction compared to the cytosol at both age groups (∼10-12-fold; Fig. S4B-C) (VGLUT2 signal (a.u.) normalized to GAPDH loading control shown as mean ± s.e.m. Input: P3 14.99 ±5.57, P7 19.40 ±7.50; Cytosol (Cyt): P3 8.98 ±2.14, P7 9.29 ±2.66; Synaptosome (Syn): P3 94.45 ±17.28, P7 114.9 ±47.13 Fig. S4C). Analysis of total GSK3β protein showed that it is also enriched in the synaptosomal fraction compared to the cytosol at both P3 and P7 (∼5-9-fold enrichment, statistically significant at P3; Fig. S4D, F) (GSK3β total signal (a.u.; averaged signal from blots co-labeled with pY216 and pS9 antibodies) normalized to GAPDH loading control shown as mean ± s.e.m. Cytosol: P3 7.73 ±1.98, P7 5.95 ±1.64; Synaptosome: P3 41.21 ±8.31, P7 47.99 ±21.66 Fig. S4F). Interestingly, the two phosphorylation states of GSK3β showed distinct patterns of developmental expression and synaptic localization (Fig. S4D-E). Levels of active GSK3β (pY216) were higher in the synaptosomal fraction (Syn) compared to the cytosol (Cyt) (∼40% at P3, ∼10% at P7) but stable across these developmental stages within each cellular compartment (GSK3β pY216 signal (a.u.) normalized to GSK3β total shown as mean ± s.e.m. Cytosol: P3 0.09 ±0.02, P7 0.10 ±0.02; Synaptosome: P3 0.13 ±0.03, P7 0.11 ±0.02 Fig. S4E). Conversely, inhibited GSK3β (pS9) was significantly more enriched in the cytosol than in synaptosomes (by ∼60%) at both ages and was also developmentally regulated, with its levels decreasing significantly (by ∼25%) from P3 to P7 in both compartments (GSK3β pS9 signal (a.u.) normalized to GSK3β total shown as mean ± s.e.m. Cytosol: P3 0.26 ±0.01, P7 0.19 ±0.02; Synaptosome: P3 0.16 ±0.01, P7 0.12 ±0.01 Fig. S4E). Together, these data demonstrate that GSK3β is present within synaptic compartments during the period of GPC4- and TSP1-mediated synaptogenesis, in line with our IHC results (Fig. 4A-H), and reveal that its subcellular distribution is phosphorylation state-dependent, suggesting distinct activity levels between the cytosol and synapse, as well as developmental stage^97,98^. Specifically, the reduction in inhibitory phosphorylation from P3 to P7, resulting in an overall increase in GSK3β activity, coincides with the developmental shift from silent to active synapse formation, supporting its role as a regulator of these synapse types.

To expand on our observations that GPC4 can activate GSK3β, we utilized live, metabolically active synaptosomes, which allow for real-time, *ex vivo* analysis of protein modifications such as phosphorylation^99^. We isolated live synaptosomes from the superior colliculus of P3-4 wild type (WT) mice, a developmental timepoint when active synapse pathways have not yet fully initialized^96^, allowing us to examine the effects of exogenous GPC4 application with high sensitivity. Synaptosomes were treated for 1 hour at 37°C with GPC4 or Forskolin, which induces pS9 phosphorylation of GSK3β^100^, and was used here as a positive control to confirm both the viability of the freshly isolated synaptosomal preps and the presence and capacity of GSK3β for phosphorylation modifications (Fig. S4G-L). Enrichment of synaptic components was validated by analyzing VGLUT2 levels (Fig. S4G-H) as in our previous experiment (Fig. S4B-C) (VGLUT2 signal (a.u.) normalized to GAPDH loading control shown as mean ± s.e.m. Input: 0.58 ±0.15; Cytosol: 0.29 ±0.06; Synaptosome: Vehicle 1.0 ±0.27, Forskolin 0.94 ±0.23, GPC4 1.09 ±0.28 Fig. S4H). We observed a significant increase in GSK3β pY216 levels in GPC4 treated synaptosomes (∼15% compared to Vehicle; Fig. S4I-J), with no change in GSK3β pS9 (Fig. S4I, K), consistent with our *in vitro* and *in vivo* data (Figs. 1-4). As expected, Forskolin treatment induced GSK3β pS9 phosphorylation (∼40% compared to Vehicle; Fig. S4K), with no change in pY216 levels (Fig. S4J). These effects were specific to phosphorylated states as no difference in the levels of total GSK3β were observed by these treatments (Fig. S4I, L) (GSK3β phosphorylated signal (a.u.) normalized to GSK3β total shown as mean ± s.e.m. Synaptosome GSK3β pY216: Vehicle 0.3 ±0.02, Forskolin (Forsk) 0.28 ±0.03, GPC4 0.34 ±0.02 Fig. S4J; GSK3β pS9: Vehicle 0.22 ±0.04, Forskolin (Forsk) 0.30 ±0.04, GPC4 0.22 ±0.03 Fig. S4K; GSK3β total signal (a.u.; averaged signal from blots co-labeled with pY216 and pS9 antibodies) normalized to GAPDH loading control shown as mean ± s.e.m. Synaptosome total GSK3β: Vehicle 4.95 ±1.79, Forskolin (Forsk) 4.95 ±1.78, GPC4 4.89 ±2.0 Fig. S4L). These results demonstrate, that GPC4 can acutely regulate GSK3β phosphorylation, further supporting this pathway’s function *in vivo*.

Next, we asked how GPC4 loss affects the different GSK3β phosphorylation states and analyzed synaptosomes from the superior colliculus of P7 WT and GPC4 KO mice (Fig. 4I-L). We first verified that synaptosomal fractions from both genotypes were similarly enriched for the presynaptic marker VGLUT2 (Fig. S4M-N) (VGLUT2 signal (a.u.) normalized to GAPDH loading control shown as mean ± s.e.m. Input: WT 5.80 ±1.13, KO 5.53 ±0.99; Cytosol: WT 2.72 ±0.68, KO 2.35 ±0.47; Synaptosome: WT 22.35 ±4.56, KO 24.89 ±6.32 Fig. S4N). Comparison of phosphorylated GSK3β levels revealed that GPC4 KO mice had significantly lower (∼9%) active GSK3β (pY216) in synaptosomes (Syn), with no change in the cytosolic (Cyt) fraction (Fig. 4I-J) (GSK3β pY216 signal (a.u.) normalized to GSK3β total shown as mean ± s.e.m. [fold change relative to WT] GPC4 KO: Cytosol 1.15 ±0.07, Synaptosome 0.91 ±0.03 Fig. 4J). For GSK3β pS9, we observed significantly higher levels in the cytosol of GPC4 KO mice compared to WT with no difference in the synaptosomes (Fig. 4I, K) (GSK3β pS9 signal (a.u.) normalized to GSK3β total shown as mean ± s.e.m. [fold change relative to WT] GPC4 KO: Cytosol 1.80±0.61, Synaptosome 1.24 ±0.24 Fig. 4K). These effects were specific to phosphorylation states, as total GSK3β levels were not significantly different between genotypes (although a trend toward reduced levels in the KO samples was noted; Fig. 4I, L) (GSK3β total signal (a.u., averaged signal from blots co-labeled with pY216 and pS9 antibodies) normalized to GAPDH loading control shown as mean ± s.e.m. [fold change relative to WT] GPC4 KO: Cytosol 0.91 ±0.03, Synaptosome 0.92 ±0.07 Fig. 4L). Collectively, these results demonstrate that GPC4 is required to maintain the proper balance of GSK3β activity (and possibly, total protein levels) during this developmental period. In the absence of GPC4, this balance is disrupted, resulting in both reduced synaptic GSK3β activation (pY216) and increased cytosolic inhibition (pS9). These findings support the role of GSK3β as a key downstream mediator of GPC4 signaling.

### Visual threat responses are disrupted in mice lacking GPC4 and retinal RPTPδ

GPC4 KO mice have been reported to exhibit synaptic activity deficits in the hippocampus *in vivo*^29^ and behavioral abnormalities including juvenile hyperactivity and impaired adult social interactions^101^. We further demonstrated deficits in active synapse development^39^, and GSK3β phosphorylation states in the superior colliculus, a critical region for processing visual cues, in GPC4 KO and retinal RPTPδ cKO mice (Fig. 4A-L, S4), thus linking the *in vitro* findings with *in vivo* structural synapse development. However, it remained unknown whether these visual circuit abnormalities affect the correct development of vision-related behaviors. To test this, we quantified mice defensive behaviors in response to a threatening visual stimulus. We employed a well-established looming threat behavioral paradigm, in which an expanding black disc is projected above the testing arena, mimicking a looming predator^102–106^ (Fig. 4M-N, see Methods and^102,103^). Our protocol was designed to assess both the initial naïve response to the stimulus (Day 1) and behavioral adaptation 24 hours later (Day 2; Fig. 4M). We quantified three primary defensive behaviors: freezing (Freeze), defined as complete immobility; escaping (Escape), defined as movement towards, and entering the shelter; and freeze-then-escape (Freeze+Escape), a sequential combination of both (Fig. 4O; see Methods). To assess general ambulatory abilities, anxiety, and exploratory drive (which can affect defensive responses), we also quantified locomotion (velocity and arena localization; Fig. 4T-U, Fig. S5D-E) both during the stimulus and throughout the daily testing period (up to 13 minutes). To analyze the lasting behavioral impact of the observed early synaptic developmental deficits, we tested mice at P30 (1 month old), when synapses are stabilized and wild type (WT) mice exhibit robust defensive responses to the looming threat, based on our previous work^102,103^.

Wild type mice of both genetic lines responded to the looming stimulus on both testing days (Day 1, Day 2; D1/D2) with various behaviors including Freeze (Fig. 4P, Fig. S5F), Escape (Fig. 4Q, Fig. S5G), and Freeze+Escape (Fig. 4R, Fig. S5H), and reduced responsiveness on Day 2 (∼30-100%, statistically significant in GPC4 KO mice Fig. 4P; PTPRD f/f mice Fig. S5G; and PTPRD f/f;cre mice Fig. S5H), suggesting behavioral adaptation. In GPC4 KO mice, Freeze responses on Day 1 were significantly higher than WT (∼4-fold; Fig. 4P) and showed robust behavioral adaptation as evident by no recorded Freeze responses on Day 2 for KO mice (Fig. 4P). On the other hand, Escape responses were significantly lower in GPC4 KO mice than WT (∼50%) and were equally low on both testing days (Fig. 4Q), while Freeze+Escape responses were similar across genotypes (Fig. 4R) (Average responses data shown as median with [range] Freeze: WT D1 0 [0-0.4], D2 0 [0-0.6]; KO D1 0.2 [0-0.4], D2 0 [0-0] Fig. 4P; Escape: WT D1 0.6 [0-1.0], D2 0.4 [0-0.8]; GPC4 KO D1 0.2 [0-0.4], D2 0 [0-0.5] Fig. 4Q; Freeze+Escape: WT D1 0 [0-0.6], D2 0 [0-0.5]; KO D1 0 [0-0.8], D2 0 [0-0.5] Fig. 4R). Similarly, RPTPδ cKO (f/f;cre) mice of both sexes (M/F) showed significantly reduced Escape responses on Day 1 than the control (f/f) groups (∼60%; Fig. S5G), while Freeze and Freeze+Escape responses were similar across genotypes (Fig. S5F, H) (Average responses data shown as median with [range] Freeze: PTPRD f/f M D1 0 [0-0.4], D2 0 [0-0.2]; F D1 0 [0-0.2], D2 0 [0-0.25]; PTPRD f/f;cre M D1 0 [0-0.6], D2 0 [0-0.6]; F D1 0 [0-0.25], D2 0 [0-0.33] Fig. S5F; Escape: f/f M D1 0.4 [0-1.0], D2 0.2 [0-0.6]; F D1 0.22 [0-0.8], D2 0 [0-0.2]; f/f;cre M D1 0.2 [0-0.6], D2 0 [0-0.6]; F D1 0 [0-0.4], D2 0 [0-0.4] Fig. S5G; Freeze+Escape: f/f M D1 0.2 [0-0.6], D2 0 [0-0.5]; F D1 0.22 [0-0.6], D2 0 [0-0.6]; f/f;cre M D1 0.25 [0-0.75], D2 0 [0-0.8]; F D1 0.2 [0-0.6], D2 0.2 [0-0.5] Fig. S5H). Overall, Escape was the most frequent response in WT/f/f mice of both genetic lines (∼30-50% of all responses; Fig. 4S, Fig. S5L), Freeze+Escape was most frequent in naïve RPTPδ cKO mice (∼24%, statistically significant in males; Fig. S5L), while naïve GPC4 KO mice exhibited all response types with similar frequency (∼20% on Day 1; Fig. 4S) (Data shown as percentage of different response types out of total response number per day [%] GPC4 KO line: Freeze WT D1 6.17%, D2 10.66%; KO D1 20.58%, D2 0%; Escape: WT D1 54.32%, D2 40.00%; KO D1 20.58%, D2 13.33%; Freeze+Escape WT D1 17.28%, D2 6.66%; KO D1 20.58%, D2 10.00% Fig. 4S; RPTPδ cKO line: Freeze PTPRD f/f M D1 6.45%, D2 6.55%; F D1 2.70%, D2 5.26%; PTPRD f/f;cre M D1 9.85%, D2 8.45%; F D1 8.82%, D2 6.25%; Escape f/f M D1 41.93%, D2 21.31%; F D1 29.72%, D2 5.26%; f/f;cre M D1 19.71%, D2 14.08%; F D1 11.76%, D2 9.37%; Freeze+Escape f/f M D1 24.19%, D2 9.83%; F D1 24.32%, D2 13.15%; f/f;cre M D1 35.21%, D2 15.49%; F D1 26.47%, D2 15.62%; Fig. S5L). Altogether, these data suggest that GPC4/ RPTPδ-mediated regulation of GSK3β and subsequent synapse development is critical for the proper maturation of visual threat responses.

To compare responsiveness to the looming stimulus at the group level, we quantified percent of responding mice, represented as individuals who respond to at least one trial per day, out of total group number and observed no difference between WT/PTPRD f/f and the respective GPC4 KO/PTPRD f/f/;cre groups across test days for either response type (though a trend towards increased percent freezing mice was observed in naïve GPC4 KO group compared to WT). In some cases, we also observed decreased percent responding mice on Day 2 of the experiment (statistically significant for Freeze response in GPC4 KO group Fig. S5A, and Freeze+Escape response in PTPRD f/f;cre males Fig. S5K) indicating that behavioral adaptation can occur both at the individual level (e.g., decreased number of responsive trials for each mouse) and group level (reduced number of mice responding overall) (Percent of mice responding to at least one trial per day [%] GPC4 KO line: Freeze WT D1 23.52%, D2 29.41%, KO D1 71.42%, D2 0%, Fig. S5A; Escape WT D1 82.35%, D2 82.35%; KO D1 85.71%, D2 42.85% Fig. S5B; Freeze+Escape WT D1 47.05%, D2 29.41%; KO D1 28.57%, D2 28.57% Fig. S5C; RPTPδ cKO line: Freeze PTPRD f/f M D1 23.07% D2 30.76, F D1 12.5% D2 25%, PTPRD f/f;cre M D1 20%, D2 20%, F D1 42.85%, D2 28.57% Fig. S5I; Escape f/f M D1 84.61%, D2 61.53%, F D1 75%, D2 25%; f/f;cre M D1 60%, D2 46.66%, F D1 42.85%, D2 28.57% Fig. S5J; Freeze+Escape f/f M D1 69.23%, D2 30.76%; F D1 75%, D2 25%; f/f;cre M D1 86.66%, D2 40%; F D1 71.42%, D2 57.14% Fig. S5K). Taken together, these results demonstrate that the observed behavioral deficits reflect changes across the entire KO/cKO populations, rather than being driven by a small subset of individuals.

The reduced defensive responses, particularly escaping to the shelter, could be due to inherent differences in ambulatory activity or anxiety levels between the genotypes. To rule out locomotion deficits as an underlying cause, we compared the average velocity of WT and GPC4 KO mice during the 9 second stimulus presentation and across the entire daily testing period (up to 13 minutes). We found no significant differences in velocity between WT and GPC4 KO groups, indicating that the impaired defensive behavior is not a secondary consequence of a general motor deficit (Data shown as mean ± s.e.m. velocity [cm/sec] during stimulus: WT D1 5.61 ±0.24, D2 5.83 ±0.22; KO D1 4.74 ±0.33, D2 5.61 ±0.50 Fig. S5D; velocity over total testing duration: WT D1 3.98 ±0.23, D2 3.91 ±0.19; KO D1 3.71 ±0.16, D2 4.13 ±0.46 Fig. S5E).

Because mouse velocity can change dramatically as animals freeze or escape during the stimulus, we performed a more detailed analysis by binning frame-wise velocity data into five stages encompassing key phases of the looming stimulus (e.g., appearance, expansion, and fully expanded states, stages 1-5; Fig. 4N, T). WT mice on Day 1 (naïve, D1) exhibited a significant increase in velocity during stimulus expansion (∼2-fold at peak stage 3 compared to stage 1; Fig. 4T), a behavior consistent with their predominant Escape response (Fig. 4S).

Although GPC4 KO mice also showed an increase in velocity during this phase (∼1.8-fold at peak stage 3 compared to stage 1), their peak velocity was significantly lower than that of WT mice (∼25% decrease comparing WT and KO stage 3; Fig. 4T) despite similar initial velocity (stages 1-2). This blunted velocity profile in the KO group likely reflects their higher incidence of freezing, which counteracts the increase in velocity from escape responses (velocity data shown as mean ± s.e.m. [cm/sec] WT: D1 stage1 4.26 ±2.75, stage2 6.56 ±4.26, stage3 8.74 ±6.53, stage4 5.45 ±5.71, stage5 3.00 ±2.77; KO: stage1 3.69 ±2.62, stage2 5.54 ±4.22, stage3 6.70 ±6.68, stage4 3.74 ±3.37, stage5 3.79 ±3.43 Fig. 4T). On Day 2 (D2), velocity did not significantly differ across the stimulus phases in either genotype, consistent with the overall observed behavioral adaptation when mice continued normal exploration exhibiting no response to the stimulus (velocity data shown as mean ± s.e.m. [cm/sec] WT: D2 stage1 5.64 ±4.11, stage2 5.94 ±3.92, stage3 6.94 ±5.12, stage4 5.90 ±4.52, stage5 4.76 ±4.16; KO: stage1 5.08 ±3.33, stage2 6.87 ±5.56, stage3 5.72 ±4.07, stage4 6.09 ±4.52, stage5 5.1 ±4.31 Fig. 4T).

These results demonstrate that despite having comparable overall ambulatory activity, GPC4 KO mice display a distinct pattern of defensive responses compared to WT mice. Finally, to assess differences in anxiety-like behavior, we quantified time spent in the center versus the periphery of the arena and found no significant differences between genotypes or across testing days, as all mice robustly preferred the periphery (∼85%) over the center (∼15%) (Fig. 4U). In conclusion, mice lacking GPC4 or RPTPδ exhibit impaired defensive behaviors to visual threats despite normal motor activity and anxiety, providing a functional link between early defects in GSK3β signaling and synaptogenesis and the long-term performance of the visual circuits.

## DISCUSSION

This study identifies GSK3β as a central effector of astrocyte-mediated synapse formation, acting as a molecular switch controlled by its phosphorylation state. We demonstrate that the active synapse-regulating factor GPC4 promotes presynaptic GSK3β activation (pY216) likely by inhibiting RPTPδ receptor phosphatase activity, while the formation of silent synapses by TSP1 requires presynaptic GSK3β inhibition (pS9), and involves RPTPσ phosphatase activity. Notably, pharmacological inhibitors of GSK3β globally blocked synaptogenesis in both retinal ganglion and cortical neuronal cultures, highlighting the conserved and fundamental role for activated GSK3β in this process. The physiological relevance of this pathway *ex* and *in vivo* was supported by our findings that GPC4 treatment of isolated metabolically active superior colliculus (SC) synaptosomes increased GSK3β pY216 levels, while mice lacking GPC4 or retinal RPTPδ exhibited reduced GSK3β pY216 levels in the SC and displayed impaired visual-threat behaviors at P30, which rely on proper function of the SC circuits. Together, these results establish a novel mechanistic framework linking astrocyte signaling to neuronal GSK3β-mediated pathways that direct specific synapse fates. By revealing how GSK3β phosphorylation states regulate active and silent synapses, this work provides a crucial foundation for understanding circuit development and may inform the development of more selective GSK3β-targeted therapeutics.

GSK3β is a well-established regulator of neuronal function including morphogenesis, synapse development, and plasticity^62^. As a constitutively active kinase, its activity is dynamically controlled via mechanisms of inhibition or further activation^62^. Studies have shown that both increasing and decreasing GSK3β activity can have significant, and often conflicting impacts on synaptic development and function. For example, GSK3β inhibition by pharmacological approaches or genetic deletion impaired multiple synaptic processes including axonal growth and filopodia dynamics^107^, expression levels and trafficking of synaptic proteins including AMPA and NMDA receptors^58,59,108^ and PSD95^72^, reduced synaptic activity in the hippocampus, and disrupted fear memory and anxiety behaviors^72^. Contrary to that, other studies show that GSK3β inhibition enhances dendritic growth^109^ and presynaptic protein expression^108^ in hippocampal cultures and is required for long-term potentiation (LTP) induction^61,110^. Still, increasing GSK3β activation has been associated with synaptic dysfunction^67^ including dendritic shrinkage^57^ ^109^, disrupted spine dynamics^107^ and morphology^69^, perturbed long term potentiation^61,70^, and behavioral deficits^69,111^. Notably, GSK3β activity is also elevated in a wide range of neurological disorders both in animal models and human patients, such as following exposure to drugs of abuse such as methamphetamine^112^, depression^111,113^, autism spectrum disorder^14,89,114^, schizophrenia^69^, and Alzheimer’s disease^52,115–117^. In many cases, disease phenotypes were normalized by treating animals with various pharmacological inhibitors of GSK3β^14,71,118–120^.

However, despite promising results in animal studies, clinical trials utilizing GSK3β inhibitors have not been successful due to safety and efficacy issues^121^.

Thus, while it is clear that the overall dysregulation of GSK3β activity is detrimental, the usage of global GSK3β activity manipulations such as by pharmacological or genetic approaches makes it difficult to resolve its neuronal compartment-specific roles. Indeed, our data shows that pharmacological inhibition of GSK3β blocks synaptogenesis in both retinal and cortical neuronal cultures, in line with previous work^58,59,108^. However, the more targeted approach employed here also reveals distinct requirements for GSK3β activity in axonal versus dendritic compartments. While activation of presynaptic (but not postsynaptic) GSK3β induces active synapses, its axonal inhibition is important for silent synapse formation (Figs. 1-2, S2-S3), suggesting that the sub-cellular localization of GSK3β is as important as its activity state. These findings may explain how a single neuron can concurrently execute distinct, even opposing, synaptogenic programs, by engaging distinct substrates and cellular pathways downstream of GSK3β, providing a potential mechanism that reconciles the conflicting results seen with global activity manipulations in prior studies. The downstream targets of GSK3β that mediate distinct synapse types are yet unknown and will be revealed in future work. Determining these effectors will be critical for developing targeted therapies that go beyond the global GSK3β inhibitors currently being tested^121^, allowing to correct deficits arising from GSK3β dysregulation, while sparing its essential synaptogenic roles.

This presents a significant challenge, as GSK3β is a highly promiscuous kinase with over 100 known substrates^62^, and is itself regulated by numerous kinases and phosphatases^56^. Our work begins to address this challenge by focusing on specific upstream regulators (LAR-RPTP phosphatase receptors), and cellular outcomes (active and silent synapse formation). LAR-RPTPs are well-established regulators of axon guidance and synapse formation^41,42^. Their dysfunction is associated with multiple neurological deficits and disorders including neurite outgrowth deficiency, memory and learning deficits^77,122,123^, CNS injury^124,125^, drug addiction^94^, and Alzheimer’s disease^75^. Our prior^39^ and current work demonstrates that LAR-RPTP family members are differentially involved in GPC4- and TSP1-induced synaptogenesis, linking these extracellular signals with intracellular neuronal GSK3β regulation. It was shown that LAR-RPTPs can dephosphorylate GSK3β *in vitro*^75^, while enhanced tyrosine phosphorylation of GSK3β isoform GSK3α, was observed in C. elegans knockout of the LAR-RPTP ortholog ptp3^76^, suggesting GSK3β as a substrate of these receptors. Others show LAR-RPTPs involvement in GSK3β inhibition via the Wnt/β-catenin^77^ and Akt-mediated pathways^126^. Our work supports these findings demonstrating that pharmacological inhibition of RPTPδ phosphatase activity^95^ mimics the effects of GPC4 treatment with increased NP1 release, synapse number, and GSK3β pY216 levels (Fig. 3). We also observed LAR-RPTPs involvement in the TSP1-mediated pathway (Fig. 3). Since TSP1 induces GSK3β inhibition via serine 9 phosphorylation, it is unlikely that it acts to promote direct interaction between the receptor and GSK3β, but rather, by potential activation of upstream signaling pathways such as Akt, which can inhibit GSK3β^126^.

Consistent with this hypothesis, we observed increased levels of β-catenin, a downstream target of GSK3β inhibition, following TSP1 treatment (Fig. S3). Collectively, these findings suggest a complex interaction between astrocytic proteins and neuronal LAR-RPTPs to bidirectionally regulate GSK3β activity, though the specific components of these pathways remain to be determined.

With this, our work provides the first mechanistic link between astrocytic signals and neuronal GSK3β, demonstrating that astrocyte-secreted GPC4 and TSP1 engage LAR-RPTPs and GSK3β-dependent pathways to direct the formation of specific synapse types. We observed that in the WT superior colliculus *in vivo*, serine phosphorylated GSK3β (pS9; inhibited) levels peak at P3, significantly reducing at P7. However, GPC4 KO mice exhibit increased GSK3β pS9 compared to WT and reduced GSK3β pY216, suggesting potential developmental delay of active synaptogenesis (Fig. 4). Indeed, P30 GPC4 KO mice exhibited reduced Escape responses, but significantly increased Freeze responses to the looming threat (Fig. 4, S5), a behavior profile that is more characteristic of younger ages^102^. Given that neurons can integrate multiple synaptogenic cues from both intrinsic and extrinsic sources during synaptic development, our results suggest that astrocyte-derived factors may actively compete to interact with neuronal receptors inducing distinct cellular pathways that determine the identity of nascent synapses. For example, GSK3β inhibition by TSP1 at early stages would prevent the premature activation of synapses by GPC4, allowing for silent/active synapse balance to form. Future studies will test this hypothesis, providing critical insight into how distinct neuronal pathways intersect to enable the sequential synapse formation and activation during circuit assembly.

Beyond development, this work has important implications for understanding how synaptic mechanisms can drive neurodegeneration. Specifically, it highlights how pathways necessary for synapse formation during development can become maladaptive later in life. For example, in addition to its critical role in synaptogenesis, GPC4 has emerged as an important player in neurodegeneration. Several studies have linked GPC4 with APOE and Aβ toxicity and implicated it in Tau hyperphosphorylation in Alzheimer’s disease^127–129^, while GPC4 serum levels have also been associated with cognitive assessment scores in Parkinson’s disease patients suggesting its involvement in the pathology of this disease^130^. Similarly, LAR-RPTPs have been implicated in neurodegenerative processes and Alzheimer’s disease pathology^75,131^, while hyperactivation of GSK3β is a well-established hallmark of neurodegeneration^52,116^, and reducing its activity is a major therapeutic effort^52,121^. Notably, synapse loss is a central feature of the aging brain^23,132^, yet simply reactivating any developmental synaptogenic pathway could paradoxically exacerbate neurodegeneration, for example, by promoting GSK3β hyperactivation rather than synapse formation. Thus, deciphering the context-dependent regulation of these synaptogenic pathways is critical to identify therapeutic targets that promote beneficial synaptic effects while avoiding pathological outcomes.

## RESOURCE AVAILABILITY

Requests for further information and resources should be directed to and will be fulfilled by the lead contact, Isabella Farhy-Tselnicker.

## ACKNOWLEDGEMENTS

This work was supported by the Mass Spectrometry Core of the Salk Institute with funding from NIH-NCI CCSG: P30 014195 and the Helmsley Center for Genomic Medicine. We thank J. Moresco and J. Diedrich for technical support. We thank Farhy lab former undergraduate member Matthew A. McGregor for help with mouse behavioral assays. This work was funded by Salk Women in Science Special Award to IFT, NIH R01NS133047 to IFT, and NS133047 to JM.

## AUTHOR CONTRIBUTIONS

MBG conceptualized, conducted all cell culture preparation and experiments, immunocytochemistry, imaging, biochemistry and synaptosome experiments, and analyzed the data. GLA and GI conducted immunohistochemistry and confocal imaging. GLA and JM conducted behavioral experiments. IFT conceived the project, supervised all experiments and data analysis. IFT and MBG wrote the paper with input from authors.

## SUPPLEMENTAL INFORMATION

Supplemental document S1 containing 5 supplemental figures

## MATERIALS AND METHODS

### Animals

All animal work was approved by the Texas A&M University Institutional Animal Care and Use Committee (Animal Use Protocol #2026-0262). For all experiments involving neonatal mice, animals were rigorously examined to ensure testing is performed at correct developmental stages, including monitoring for eye opening, body size, and fur appearance according to the Jackson labs mouse developmental chart^133^.

### Rats

Sprague-Dawley rats (Charles Rivers) were maintained in the Texas A&M University Interdisciplinary Life Sciences Building (ILSB) animal facility under a 12-hour light:dark cycle with ad libitum access to food and water. Rat pups (male and female) were used at P1-3 for primary cortical astrocyte and immunopanned cortical neuronal cultures, and at P4-P7 for preparation of immunopanned retinal ganglion cell (RGC) neuronal cultures.

### Mice

Mice were maintained in the Texas A&M University ILSB animal facility, under a 12-hour light:dark cycle with ad libitum access to food and water. The following lines were used:

### Wild type

(WT;C57Bl6/J) were purchased from Jackson Labs and bred in-house (Jax #000664). Mice were used for breeding and backcrossing.

### GPC4 KO

B6;129S5-Gpc4tm1Lex/Mmucd (#032331-UCD) mice were obtained from the Allen lab at the Salk Institute and previously characterized in^29,39^. The line was originally obtained from the Mutant Mouse Regional Resource Center (MMRRC) generated by Genentech, Inc. Mice were backcrossed to C57Bl6/J background (Jax #000664) for at least 6 generations prior to conducting experiments. For the generation of experimental mice, mice were bred as Gpc4+/- (het) female x Gpc4+/y (WT) male. All experiments were performed using males (Gpc4 is on the X chromosome; experiments compared Gpc4+/y with Gpc4-/y).

### PTPRD floxed

was obtained from the Allen lab at the Salk institute and previously characterized in^39^. The line was originally obtained from the Wellcome Trust Sanger Institute Mouse Genetics Project (Sanger MGP) (Ptprdtm2a(KOMP)Wtsi). To generate mice with a floxed PTPRD allele, mice were crossed to the Rosa Flp1 line (Jax #009086) to remove the neomycin cassette, producing a line where exon 22 (ENSMUSE00000526394) of the consensus sequence (ENSMUST00000173376.7) is flanked by loxP sites. Expression of cre recombinase will remove exon 22 leading to a frameshift and premature stop codon, which is predicted to lead to nonsense mediated decay of the mRNA^39^. Mice were maintained as homozygous for floxed PTPRD on a C57Bl6/J background and crossed to mice expressing cre recombinase for experiments.

### Pax6-α-cre

was generated by Peter Gruss lab at the Max Planck Institute of Biophysical Chemistry, Gottingen, Germany as described^134^ and obtained from Allen lab at the Salk Institute. Mice were backcrossed to C57Bl6/J (Jax #000664) for 3-4 generations before being crossed to the PTPRD flox line and validated in^39^.

### RPTPδ cKO

to obtain mice lacking PTPRD in the retina, PTPRD f/f mice were bred to PTPRD f/f;Pax6-α-cre expressing (f/f;cre) mice. PTPRD f/f mice positive or negative for cre were compared in each experiment as sex matched pairs. Both male and female mice were used.

For visually-evoked defensive behavioral testing, to minimize subject variability due to handling and life experience differences, mice were minimally handled by experimenters, and only mice born and raised in the animal facility of the laboratory were used for experiments. Male and female cohorts were tested on separate days.

All behavioral testing and tissue collection were performed between 1-6 PM.

### Mouse Tissue collection

Tissue was collected at postnatal day (P) 6-8 for immunohistochemistry (IHC) P3-4, 6-8 for biochemistry analysis, and at P33 following behavioral testing.

### Histology

mice were anaesthetized by I.P. injection of 100 mg/kg Ketamine /20 mg/kg Xylazine mix (obtained from Comparative Medicine Program at Texas A&M University) and transcardially perfused with PBS, then 4% PFA at room temp. Brains were removed and incubated in 4% PFA overnight at 4°C, then washed 3 times for 5 min with PBS, and cryoprotected in 30% sucrose for 2-3 days, before being embedded in TFM media (VWR #100496-345), frozen in dry ice-ethanol slurry solution, and stored at -80°C until use. Brains were sectioned using a cryostat (Leica CM1950) in sagittal or coronal orientations depending on experimental needs at a slice thickness of 18-20 µm. Sections were mounted on Superfrost plus slides (Fisher #1255015) and either used immediately for histological procedures (IHC) or stored at -80°C for later use. For each mouse line, 2-3 sections were imaged and analyzed (technical replicates), data collected from 5-9 mice from each genotype (biological replicates).

### Biochemistry

(e.g., synaptosome isolation and western blot) mice were injected I.P. with 100 mg/kg Ketamine /20 mg/kg Xylazine mix (obtained from Comparative Medicine Program at Texas A&M University). Then, brains were rapidly removed and the region of interest (e.g., superior colliculus, SC) dissected in ice-cold PBS using a brain matrix for 1 mm coronal sections (Electron Microscopy Sciences #69080-C). Brain tissue was snap frozen and kept at -80°C until use. For live synaptosome experiments (Fig. S4G-L, see below), mice were decapitated using sharp scissors upon dissection, tissue was immediately processed for synaptosome isolation and treatment. Experiments were performed using 1-2 mice per experimental group (technical replicates) and repeated 4-7 times (biological replicates).

### Synaptosome Isolation from mouse brain

Synaptosomes were isolated using a commercial kit (Syn-PER synaptic protein extraction reagent, Thermo Fisher Scientific #87793) following manufacturer’s instructions. Frozen superior colliculus brain tissue was removed from -80°C and quickly transferred to a prechilled dounce homogenizer (Sigma Aldrich, Millipore Sigma #D9063) containing 1 ml of ice-cold Syn-PER synaptic protein extraction reagent (for samples from P6-7 mice) or 500 µl (for samples from P3-4 mice) (Thermo Fisher Scientific #87793) with Halt protease (Thermo Fisher Scientific #87785) and phosphatase inhibitors (Thermo Fisher Scientific #78420). Brain tissue was homogenized on ice with 10 slow strokes of pestle A, followed by 10 strokes of pestle B. Homogenized samples were centrifuged at 1200 x g for 10 min at 4°C, and supernatant transferred to a new tube. 20 µl was removed and stored on ice (input sample) for later analysis. Supernatant was centrifuged at 15,000 x g at 4°C for 20 min to generate the cytosolic fraction and synaptosome pellet. The pellet was resuspended in 50 µl of Syn-PER synaptic protein extraction reagent with protease and phosphatase inhibitors. Protein concentration was measured using BCA assay (Thermo Fisher Scientific #A53226). For western blot analysis, samples containing 5 µg total protein were prepared for each fraction and heated at 95°C for 5 min. For each experiment, synaptosomes from WT and GPC4 KO pairs (Fig. 4I-L, S4M-N) or P3 and P7 WT pairs (Fig. S4B-F) were isolated and analyzed on the same day. Data was collected from 4-7 mice per experimental group (biological replicates) using one mouse per genotype/age for each prep (technical replicates). Male mice were used.

### For live synaptosome experiments

(Fig. S4G-L), fresh superior colliculus brain tissue was dissected, transferred to ice cold homogenizer containing pre-chilled syn-PER reagent (with Halt protease inhibitors Thermo Fisher Scientific #87785) and immediately homogenized and centrifuged as above. Input and cytosolic fractions were kept on ice for later analysis. The synaptosome pellet was resuspended in 100 µl HEPES Ringer solution containing 140 mM NaCl (Sigma #S7653-1kg), 1 mM NaH2PO4 (Sigma #S8282-500g), 2.5 mM KCl (Sigma #P9333-500g), 2.5 mM CaCl2 (Sigma #C3306-100g), 2 mM MgCl2 (Sigma #M9272-100g), 10 mM HEPES (Sigma #H3375-250g), and 10 mM D-glucose (Sigma #G7528-250g), pH of 7.4, with Halt protease inhibitors (Thermo Fisher Scientific #87785), then divided equally by volume into experimental treatment tubes. Synaptosomes were treated with the different proteins/chemicals (e.g., GPC4, Forskolin; Fig. S4G-L) for 1 hr at 37°C with occasional agitation. Then, tubes were immediately put on ice to stop reactions and promptly used to prepare western blot samples (containing reducing sample buffer (Thermo Fisher Scientific #39000)) and heated at 95°C for 5 min. For each experiment, live synaptosomes were isolated from two pooled P3-4 C57 WT littermate pups (technical replicates) and repeated 5 times (biological replicates). Both males and females were used.

### Western Blot

Protein samples were heated in reducing sample buffer (Thermo Fisher Scientific #39000) for 45 min at 55°C (for GPC4 purifications) or 5 min at 95°C (for synaptosome experiments Figs. 4, S4). Samples were resolved on Bolt 4–12% Bis-Tris gels (Thermo Fisher Scientific #NW04125BOX or NW04120BOX) for 1 hr at 150 V. Proteins were transferred to Immobilon-FL PVDF membranes (Millipore Sigma #IPFL00010) preactivated with Methanol at 20 V for 1 hr, then blocked in 1% casein (Bio-Rad #1610782) in TBS (Bioworld #10530027-2) blocking buffer for 1 hr at room temp on a shaker. Primary antibodies were applied overnight at 4°C diluted in blocking buffer. The antibodies used were: Ms anti GSK3β pY216 (BD Trans Lab #612312, 1:400), Ms anti GSK3β pS9 (Cell Signaling Technology #9336S, 1:400), Rb anti GSK3β total (Cell Signaling Technology #27C10, 1:400), Ms anti GAPDH (Cell Signaling Technology #97166T, 1:5000), Gp anti VGLUT2 (Millipore Sigma #AB2251, 1:1000), and Rb anti Glypican-4 (Proteintech #130481AP, 1:500). Secondary antibodies Gt anti-Ms IgG, Alexa Fluor 680 (Thermo Fisher Scientific #A21058), Gt anti-Rb IgG, Alexa Fluor 800 (Thermo Fisher Scientific #A32725), Gt anti-Rb IgG, Alexa Fluor 680 (Thermo Fisher Scientific #A21109), Gt anti Ms 800 (Thermo Fisher Scientific #PIA32730), and Gt anti Gp IgG, DyLight 680 (Thermo Fisher Scientific #PISA510098) were applied for 2 hr at room temp (dilution 1:10,000). Bands were visualized using the LI-COR Odyssey CLx Infrared Imager and band intensity analyzed using the LI-COR Image Studio software. 5-20 µg/lane of tissue lysates or cellular fractions (e.g., synaptosomes) was loaded.

### Cell Culture Primary cultures

#### Retinal Ganglion Cell (RGC) neuron purification and culture

was performed as described^29,39^. Briefly, retinas from P4-P7 rat pups of both sexes (8-12 rat pups per prep) were removed and placed in DPBS (Hyclone, VWR #16750-102). Retinas were digested with Papain (Worthington #LK003176) for 30 min at 34°C, triturated in Low OVO (15 mg/ml trypsin inhibitor, Worthington Biochemical Corporation #LS003086), then High OVO (30 mg/ml trypsin inhibitor, Worthington Biochemical Corporation #LS003086) solutions. The cell suspension was then added to lectin (Vector Laboratories #L-1100) coated Petri dishes as negative panning step for 5-10 min at room temp. The remaining cells were then added to a positive panning dish coated with T11D7 hybridoma supernatant for 40 min at room temp (with slight agitation every 20 min). Following washes with DPBS to remove unbound cells, RGCs were trypsinized (Millipore Sigma #T9935) to cleave cell-antibody bond, pelleted by centrifugation, and plated on glass coverslips (Carolina Biological Supply Company #633029) coated with PDL (Millipore Sigma #P6407-5MG) and laminin (Thermo Fisher Scientific #23017015) at a density of 20,000-30,000 cells/well in a 24-well plate (for ICC) or ∼100,000-200,000 cells/well in a 6-well plate (for mass spec experiments, see below). RGCs were maintained in the following media: 50% DMEM (Thermo Fisher Scientific #11960044); 50% Neurobasal (Thermo Fisher Scientific #21103049); Penicillin-Streptomycin (Thermo Fisher Scientific #15140122); glutamax (Thermo Fisher Scientific #35050061); sodium pyruvate (Thermo Fisher Scientific #11360070); N-acetyl-L-cysteine (Millipore Sigma #A8199); insulin (Millipore Sigma #I1882); triiodo-thyronine (Millipore Sigma #T6397); SATO (containing the following: transferrin (Millipore Sigma #T1147); BSA (Millipore Sigma #A4161); progesterone (Millipore Sigma #P8783); putrescine (Millipore Sigma #P5780); sodium selenite (Millipore Sigma #S9133); and B27 (Thermo Fisher Scientific #17504044)). For complete neuronal growth media, the media was supplemented with BDNF (PeproTech #450-02-100UG), CNTF (PeproTech #450-13-100UG), and forskolin (Millipore Sigma #F6886-10MG). The next day, half of the media was replaced with media containing Floxuridine (FUDR; 13 µg/ml final concentration; Millipore Sigma #F0503) to inhibit fibroblast growth. Neurons were fed by replacing half of the media with fresh equilibrated media every 3-4 days. RGCs were maintained at 37°C/10%CO2 and kept in culture for at least 7-10 days prior to treatment to allow for full process outgrowth.

### Immunopanned pure cortical neuron purification and culture

was prepared as described^83,84^ with some modifications. Cortices from P1-3 rat pups of both sexes (3-4 pups per prep) were removed and placed in DPBS (Hyclone, VWR #16750-102), the meninges and hippocampi were removed and discarded. Cortices were diced and digested with papain (Worthington #LK003176) at 34°C for 45 min, then triturated in Low OVO (15 mg/ml trypsin inhibitor, Worthington Biochemical Corporation #LS003086), then High OVO (30 mg/ml trypsin inhibitor, Worthington Biochemical Corporation #LS003086) solutions and filtered through a Nitex mesh (Fisher Scientific #NC0569344) to obtain a single cell suspension. Cells were then added to lectin (Vector Laboratories #L-1100) coated Petri dishes as negative panning step for 5-10 min at room temp, followed by sequential incubation for 5-10 min in goat anti-mouse IgG+IgM (Jackson Immunoresearch #115-005-044) then goat anti-rat IgG+IgM (Jackson Immunoresearch #112-005-044) coated plates, then transferred to positive panning dishes coated with rat anti mouse L1 antibody (Millipore #MAB5275) for 45 min at room temp (with slight agitation every 15 min). Following 3-4 washes with DPBS to remove unbound cells, the neurons were collected, pelleted by centrifugation, and resuspended in Neuronal culture media (same recipe as for RGCs, see above) supplemented with BDNF (PeproTech #450-02-100UG), CNTF (PeproTech #450-13-100UG), and forskolin (Millipore Sigma #F6886-10MG). Neurons were plated on glass coverslips coated with PDL and laminin (as for RGCs) at a density of 20,000-30,000 cells/well in a 24-well plate. The next day, half of the media was replaced with media containing Floxuridine (FUDR; 13 µg/ml final concentration; Millipore Sigma #F0503) to inhibit fibroblast growth. Neurons were fed by replacing half of the media with fresh equilibrated media every 3-4 days. Cortical neurons were maintained at 37°C/5% CO2 for at least 7-10 days prior to treatment to allow for full process outgrowth.

### Primary cortical astrocytes preparation and culture

was prepared as described^29,39,135^. Cortices from P1-P3 rat pups of both sexes (3-4 pups per prep) were removed and placed in DPBS (Hyclone, VWR #16750-102), the meninges and hippocampi were removed and discarded.

Cortices were diced and digested with Papain (Worthington #LK003176; 330 units) for 75 min in 37°C/10% CO2 cell culture incubator. Cells were triturated in Low OVO and then High OVO containing solutions (see RGC/ cortical neuron sections for recipe) and plated in PDL coated 75cm tissue culture flasks. 3 days after plating, flasks were manually shaken to remove upper cell layers which contained mostly non astrocytic cells. 2-3 days after shake-off, ARA-C (10 mM final concentration; Millipore Sigma #C1768) was added for 48 hrs to inhibit proliferating cells, that divide faster than astrocytes. The remaining astrocytes were plated in 15 cm cell culture plates coated with PDL at 2-3X10E6 cells/dish and maintained in culture (passaged once a week) in 37°C/10%CO2 for 3-4 weeks in a medium containing: DMEM (Thermo Fisher Scientific #11960044) supplemented with 10% heat inactivated fetal bovine serum (Fisher Scientific #10437028), Penicillin-Streptomycin (Thermo Fisher Scientific #15140122), glutamax (Thermo Fisher Scientific #35050061), sodium pyruvate (Thermo Fisher Scientific #11360070), hydrocortisone (Millipore Sigma #H0888), and N-acetyl-L-cysteine (Millipore Sigma #A8199).

### Cell lines

#### T11D7 Hybridoma cells (ATCC TIB-103)

were cultured in RPMI media (Fisher Scientific #21870084) supplemented with 10% heat inactivated fetal bovine serum (Fisher Scientific #10437028), Penicillin-Streptomycin (Thermo Fisher Scientific #15140122); glutamax (Thermo Fisher Scientific #35050061); sodium pyruvate (Thermo Fisher Scientific #11360070), insulin (Millipore Sigma #I1882) and 0.1% β-mercaptoethanol (Thermo Fisher Scientific #AC125470100) from fresh-made stock. Hybridoma supernatant containing the T11D7 antibody was harvested after ∼3-4 weeks in culture by adding 1 M Tris buffer pH 8 to 5% volume, filtered to remove cell debris, aliquoted, and stored at -30°C until use.

### HEK293 cells (ATCC CRL-1573, no T antigen)

were maintained at 37°C/5%CO2 in DMEM media (Thermo Fisher Scientific #11960044) supplemented with 10% heat inactivated fetal bovine serum (Thermo Fisher Scientific #10437028), Penicillin-Streptomycin (Thermo Fisher Scientific #15140122), glutamax (Thermo Fisher Scientific #35050061), and sodium pyruvate (Thermo Fisher Scientific #11360070). Cells were passaged once a week and used until passage #25.

### Preparation of Astrocyte Conditioned Media (ACM)

Astrocytes were plated on PDL coated 15 cm tissue culture plates and allowed to reach ∼90% confluency. Cells were washed 3 times with warm DPBS to remove serum containing cell culture media and placed in a low protein conditioning media containing: 50% phenol red-free DMEM (Thermo Fisher Scientific #31053-028), 50% phenol red-free Neurobasal (Thermo Fisher Scientific #12348-017), Penicillin-Streptomycin (Thermo Fisher Scientific #15140122), glutamax (Thermo Fisher Scientific #35050061), and sodium pyruvate (Thermo Fisher Scientific #11360070). Following 3-5 days incubation, conditioned media containing the secreted proteins was collected and concentrated ∼50-fold using 10 KDa cutoff concentrators (Sartorius #76409-068). Protein concentration was measured using the Bradford assay (Bio-Rad #5000205). The amount of ACM added to neurons was 50 µg/ml.

### cDNA Constructs

The following cDNA constructs were used and transfected into cells using lipofectamine 2000 (Thermo Fisher #11668019) according to the manufacturer’s instructions.

### Glypican 4 (GPC4)

rat full length glypican 4 with an N-terminal 6 Histidine (His) tag sub-cloned into pAPtag5 vector (GenHunter) between the SfiI and XhoI sites^29^.

### GSK3β WT

human full length wild type GSK3β with a C terminal HA tag (Addgene #14753)^87^. *GSK3β S9A*: human full length GSK3β with mutation of serine 9 to alanine resulting in mutant unable to be phosphorylated at inhibitory site, with a C terminal HA tag (Addgene #14754)^86^. *<u>GSK3β K85A</u>*: human full length GSK3β with mutation of lysine 85 to alanine resulting in a kinase dead mutant with a C terminal HA tag (Addgene #14755)^64^.

### Recombinant Proteins

#### Glypican 4 (GPC4)

His-tagged glypican 4 was purified in-house as described^29,39^. HEK293 cells were transfected with His-glypican 4 cDNA using lipofectamine 2000 (Invitrogen #11668019) according to the manufacturer’s instructions. Cells were then placed in conditioning media (see ACM preparation) and incubated for 3 days. The secreted GPC4 was purified by incubating conditioning media with Ni-coated agarose beads overnight at 4°C. The next day the beads were washed 5 times with cold DPBS with protease inhibitors cocktail (Roche #04693132001). GPC4 was eluted from the beads by washing the column (Thermo Fisher Scientific #89896) with 250 mM imidazole (RPI #I52000-10.0) in DPBS, followed by two media substitution steps using concentrators (Sartorius, #76409-068) to achieve purified glypican 4 diluted in sterile DPBS. Amount and quality of protein were assessed by western blot (data not shown), and the amount of GPC4 to treat RGCs/cortical neurons was matched to the amount measured in 25 µg of ACM, as described previously^29,39^. Purified GPC4 was kept at 4°C and used within 3-4 weeks. *<u>Thrombospondin 1 (TSP1)</u>*: Recombinant mouse Thrombospondin1 (TSP1) was purchased from Novus Biologicals (#7859-TH-050); aliquoted, snap frozen, and stored at -80°C. The amount of TSP1 added to neurons was experimentally determined by previous work^39^, and was 0.25 µg/ml.

### Pharmacological Agents

*<u>RPTPδ inhibitor 7-BIA</u>*: 7-butoxy-3-hydroxy-6-methoxy-1-oxoisochromane-5-carbaldehyde (MedChemExpress #HY-115496) was dissolved in sterile DMSO to 10 mM stock, aliquoted, snap frozen, and stored at -80°C until use. 7-BIA was added to RGCs at a final concentration of 5 or 40 µM.

### GSK3ꞵ inhibitor CHIR99021

CHIR99021 dihydrochloride (Axon Medchem #2435) was dissolved in sterile DMSO to 1mM stock solution, aliquoted, snap frozen, and stored at -30°C until use. CHIR99021 was added to RGCs at a final concentration of 2.5 µM.

### GSK3ꞵ inhibitor BIO

6-bromoindirubin-3-oxime (Selleck Chemicals #S7198) was diluted in sterile DMSO to 10 mM stock solution, aliquoted, snap frozen, and stored at -80°C until use. BIO was added to RGCs/cortical neurons at a final concentration of 1 µM.

### Treatment of cultured neurons with recombinant proteins/pharmacological agents

Molecules/proteins were added to neuronal culture medium diluted to the desired final concentration (detailed in “Recombinant proteins” and “Pharmacological agents” sections) and incubated for 20 min – 6 days depending on experimental design, as stated in the text and Figure legends. For each experiment, a control group was included which was treated with the vehicle solution (e.g., DPBS, DMSO; termed “Vehicle”). In Fig. 2A-B, RGCs were pre-treated for 20 hrs with BIO prior to the 4-hr GPC4 co-treatment (resulting in total 24 hrs BIO treatment). In Fig. 2E-F, “delayed” BIO treatment refers to RGCs treated with BIO 3 days after initial GPC4 treatment to allow for GPC4-mediated synaptogenesis to initialize. In experiments involving RGC transfection with GSK3β plasmids (Fig. 2H-K, S3), neurons were treated for 6 days starting 24 hrs after transfection.

### Trypan blue Exclusion assay

The trypan blue exclusion assay procedure was performed as described^136^. RGCs treated with vehicle control or ACM with and without BIO for 6 days, or with methanol (positive control) for 5 min, were incubated in 0.2% Trypan Blue solution diluted in PBS (VWR #97063-702) for 1 min at room temp, then fixed with 4% PFA (EMS, VWR #15710) for 10 min, washed 3 times with PBS, and mounted using SlowFade Gold with DAPI mounting media (Thermo Fisher Scientific #S36939) on glass slides (Thermo Fisher Scientific #125442) and sealed with clear nail polish.

### Immunofluorescence

#### Immunocytochemistry (ICC)

To visualize pre and post synaptic compartments and GSK3β (Figs. 1-3, S2-S3), RGCs were washed with 34°C DPBS, then fixed at room temp with 4% PFA (EMS, VWR #15710) for 10 min. Cells were then washed 3 times with PBS and blocked and permeabilized in antibody buffer (150 mM NaCl; 50 mM Tris; 100 mM L-lysine; 1% BSA; pH 7.4) supplemented with 50% heat inactivated (HI) normal goat serum (Thermo Fisher Scientific #16210072) and 0.2% Triton X-100 (Millipore Sigma #T9284) for 30 min at room temp. Primary antibody was applied overnight at 4°C diluted in antibody buffer with 10% HI goat serum. The following primary antibodies were used: Ms anti GSK3β pY216 (BD Trans Lab #612312, 1:400), Ms anti GSK3β pS9 (Cell Signaling Technology #9336S, 1:400), Rb anti GSK3β total (Cell Signaling Technology #27C10, 1:400), Rt anti HA tag (Roche #11867423001, 1:1000), Gp anti VGLUT2 (Millipore Sigma #AB2251, 1:6000), Ms anti PSD95 (Thermo Fisher Scientific #MA1-045, 1:500), Rb anti Bassoon (Synaptic Systems #141002, 1:1000), Gp anti Bassoon (Synaptic Systems #141318, 1:4000), Rb anti β-catenin (D13A1; Cell Signaling Technology #8814; 1:1000). The next day, cells were washed 3 times with PBS and secondary antibody conjugated to Alexa Fluor was applied for 1 hr at room temp at a dilution of 1:1000. The following secondary antibodies were used: Gt anti Ms IgG, Alexa Fluor 488 (Thermo Fisher Scientific #A11029), Gt anti Rb IgG, Alexa Fluor 488 (Thermo Fisher #A11034), Gt anti Rb IgG, Alexa Fluor 594 (Thermo Fisher Scientific #A11037), Gt anti Gp IgG, Alexa Fluor 647 (Thermo Fisher Scientific #A21450), Gt anti Rt IgG, Alexa Fluor 555 (Thermo Fisher Scientific #A21434), Gt anti Gp IgG, Alexa Fluor 555 (Thermo Fisher Scientific #A21435), Gt anti Rb IgG, Alexa Fluor 647 (Thermo Fisher Scientific #A32733). Coverslips were washed 3 times with PBS and mounted using SlowFade Gold with DAPI mounting media (Thermo Fisher Scientific #S36939) on glass slides (Thermo Fisher Scientific #125442) and sealed with clear nail polish.

### Cell surface immunolabeling ICC

Was performed to visualize extracellular neuronal pentraxin 1 (NP1) (Figs. 2, 3) as described^39^. RGCs were incubated with Ms anti Nptx1 (BD Trans Labs #610369, 1:500) and CellTracker Red (Invitrogen #C34552, 1:2000) in culture medium for 30 min at 37°C/10% CO2 cell culture incubator. Cells were then washed 3 times with 34°C DPBS and fixed for exactly 5 min (shorter fixation time is necessary to prevent antibody permeabilization) at room temp with 4% PFA, followed by 3 washes with PBS. Then, cells were blocked for 30 min at room temp in a blocking buffer containing antibody buffer (150 mM NaCl; 50 mM Tris; 100 mM L-lysine; 1% BSA; pH 7.4) supplemented with 50% heat inactivated (HI) goat serum (Thermo Fisher Scientific #16210072).

Following 3 washes with PBS, secondary antibody Gt anti Ms Alexa 488 (Thermo Fisher Scientific A11029, 1:500) diluted in antibody buffer with 10% HI goat serum was applied for 1 hr at room temp. After washing 3 times with PBS, coverslips were mounted using SlowFade Gold with DAPI mounting media (Thermo Fisher Scientific #S36939) on glass slides (Thermo Fisher Scientific #125442) and sealed with clear nail polish.

### Immunohistochemistry (IHC)

IHC was performed as described^13,102^. Briefly, slides containing the brain sections were blocked for 1 hr at room temp in blocking buffer containing antibody buffer (100 mM L-lysine and 0.3% Triton X-100 in PBS) supplemented with 10% heat inactivated (HI) normal goat serum. Primary antibodies diluted in antibody buffer with 5% HI goat serum were incubated overnight at 4°C. The next day slides were washed 3 times for 5 min with PBS with 0.2% Triton X-100 and secondary antibodies conjugated to Alexa fluor were applied for 2 hrs at room temp. Slides were mounted using the SlowFade Gold with DAPI mounting media (Thermo Fisher Scientific #S36939), covered with 1.5 glass coverslip (Thermo Fisher Scientific #152450) and sealed with clear nail polish. The following antibodies were used: Gp anti VGLUT2 (Millipore #AB2251, 1:2000), Rb anti GSK3β pY216 (Abcam #AB75745, 1:1200). The following secondary antibodies were applied at a 1:500 dilution: Gt anti Rb Alexa 488 (Thermo Fisher Scientific #A11043), Gt anti Gp Alexa 594 (Thermo Fisher Scientific #A11076).

### Imaging and microscopy

#### Fluorescent Microscopy

was performed to image cultured neurons (Figs. 1-3, S1-S4) using a Leica THUNDER Imager with LED3 light source and sCMOS camera (Leica DFC9000) at 20X and 63X magnification. Single plane images (2048X2048 pixels) of neurons were acquired.

Example images show single plane individual neurons/ neuronal processes, as described in each Figure. For experiments examining the role of presynaptic GSK3β overexpressed in RGCs on GPC4 and TSP1-mediated synapse formation (Fig. 2G-K, Fig. S3A), axons expressing the different HA-tagged GSK3β constructs were identified as long processes contacting non-expressing neuronal soma/dendrites. For each neuron, a z-stack image was taken (step size 0.5 µm) encompassing the entire contacting axon along with the synaptic puncta present (typically 6-10 z slices). Example images are shown as maximal intensity projections showing the entire cell and axon imaged.

All experimental groups per given experiment were imaged on the same day using set exposure. 5-10 cells were imaged from each coverslip; data was collected from 2-3 coverslips per condition in each experiment (technical replicates) and repeated in 3-6 separate preps (biological replicates).

#### Bright field microscopy

was performed to image the trypan blue labeled neurons (Fig. S2G-H) using a Leica THUNDER Imager with LED3 light source and sCMOS camera (Leica DFC9000) at 20X magnification. Single plane images (2048X2048 pixels) of RGCs were acquired, data was collected from 2-3 coverslips per condition in each experiment (technical replicates) and repeated in 3 separate preps (biological replicates).

#### Confocal Microscopy

was performed to image GSK3β and VGLUT2 expression in GPC4 KO and RPTPδ cKO mice (and respective controls) superficial superior colliculus (sSC) brain sections (Fig. 4A-H) using a Zeiss LSM 900 confocal microscope at 63X magnification. For each section, 1024 X 1024 pixels (101.4X101.4X2.79 µm) z stack image was obtained (pixel size 0.09X0.09X0.31 µm; 10 slices per 2.79 µm stack) from the superficial layers of the SC, identified by dense VGLUT2 innervation. For each experiment, WT and KO/cKO pairs from each of the mouse lines were sectioned, immunostained and imaged on the same day using set exposure. Data was collected from 2-3 sections for each mouse (technical replicates) and repeated in 5-9 mice for each genotype/ treatment group (biological replicates). Example images are shown as single z plane image from same location of the stack for each genotype.

### Image Analysis and Quantification

Image analysis was performed using ImageJ (FIJI, NIH) or Imaris (Oxford Instruments).

#### Quantification of GSK3β expression levels and presynaptic colocalization in RGCs

(Fig. 1, Fig. S1) was performed using a semi-automatic custom-made macro in ImageJ. Images labeled with anti-GSK3β antibody (either specific to pY216, pS9, or total) and VGLUT2 (to mark presynaptic sites) were cropped to contain a single RGC soma and proximal dendrites and split into separate channels. Each channel was manually thresholded in the same way for each image.

The number of VGLUT2 puncta as well as the thresholded area of GSK3β signal, both in whole cell and localized within VGLUT2 ROIs (colocalized) was obtained. We prefer thresholded area quantification over intensity parameters (such as mean gray value or integrated density) as intensity parameters tend to be more variable across multiple experiments due to differences in signal intensity, reducing the robustness of the analysis. VGLUT2 puncta number and GSK3β thresholded area (whole cell and colocalized) were compared across experimental groups.

#### Quantification of cell surface NP1, pre- and post-synaptic puncta, and synapses in cultured neurons

(Figs. 2-3, S2-S4) was performed using the puncta analyzer plugin^29,39,83^ in ImageJ. Each image was cropped around a single neuronal soma and proximal dendrites, split into separate channels, and manually thresholded in the same way across treatment groups. For each channel, number of puncta was obtained. Synapses were quantified as colocalization of presynaptic puncta labeled by anti-Bassoon antibody, and postsynaptic puncta labeled by anti-PSD95 antibody. Synapse numbers were compared between experimental groups.

#### Quantification of synapses within expressing axons in RGCs

(Fig. 2, Fig. S3) was performed on 3D images using Imaris (Oxford instruments) as described^39^. The images were first cropped to contain a single RGC soma and proximal dendrites. The “surfaces” function was used to render GSK3β (WT, S9A or K85A mutants)-expressing axons. Pre- and post-synaptic puncta (Bassoon, PSD95) were rendered using the “spots” function based on size and intensity by thresholding each image in the same way; synapses were quantified for Bassoon-PSD95 puncta located within ≤ 0.5 µm from each other. Then, the number of synapses overlapping with the axon surface (within ≤ 0.3 µm from axonal surface) were obtained for each cell. Synapse numbers within expressing axons were compared between the experimental groups.

#### Quantification of GSK3β pY216 and VGLUT2 expression in the sSC brain sections

(Fig. 4) was performed on 3D images using Imaris (Oxford Instruments) as described^13,102^. The “surfaces” function was used to create volumes for VGLUT2 signal, while the “spots” function was used to render GSK3β puncta. Total number of surfaces/spots was obtained to quantify puncta numbers for each individual protein, while numbers of pre-synaptic GSK3β puncta was obtained by quantifying GSK3β ‘spots’ located within ≤0.2 µm from a VGLUT2 surface. Numbers of total and colocalized puncta were compared between the experimental groups.

#### Quantification of trypan blue positive neurons

(Fig. S2G) RGCs were manually counted using Cell counter plugin in ImageJ. Total number of each cell state (e.g., trypan blue positive vs negative) was obtained to calculate percent of trypan positive (dead) cells out of the total cells in each image.

### Mass Spectrometry

RGCs grown in 6-well plates were treated with GPC4 or Vehicle for 20 min, then lysed and stored at -80°C for mass spectrometry sample preparation and analysis. Samples were precipitated by methanol/ chloroform and redissolved in 8 M urea/100 mM TEAB, pH 8.5. Proteins were reduced with 5 mM tris(2-carboxyethyl)phosphine hydrochloride (TCEP, Sigma-Aldrich #C4706) and alkylated with 10 mM chloroacetamide (Sigma-Aldrich #C0267). Proteins were digested overnight at 37°C in 2 M urea/100 mM TEAB, pH 8.5, with trypsin (Promega #V5280). Phosphopeptide samples were enriched by Fe-NTA (Thermo Fisher Scientific #A32992). The samples were analyzed on an Orbitrap Fusion tribrid mass spectrometer (Thermo Fisher Scientific). Samples were injected directly onto a 25 cm, 100 μm ID column, packed with BEH 1.7 μm C18 resin (Waters #WAT010001). Samples were separated at a flow rate of 300 nl/min on a nLC 1000 (Thermo). Buffer A and B were 0.1% formic acid in water and acetonitrile, respectively. A gradient of 1–25% B over 180 min, an increase to 40% B over 40 min, an increase to 90% B over another 10 min and held at 90% B for a 10 min was used for a 240 min total run time. Phosphoenriched samples were analyzed by a 140 min RP gradient of 1–35% B over 110 min, an increase to 50% B over 10 min, an increase to 90% B over another 10 min and held at 90% B for a 10 min. Peptides were eluted directly from the tip of the column and nanosprayed directly into the mass spectrometer by application of 2.5 kV voltage at the back of the column. The Fusion was operated in a data dependent mode. Full MS1 scans were collected in the Orbitrap at 120k resolution. The cycle time was set to 3 s, and within these 3 s, the most abundant ions per scan were selected for CID MS/MS in the ion trap. Monoisotopic precursor selection was enabled, and dynamic exclusion was used with exclusion duration of 5 s. Protein and peptide identification were done with Integrated Proteomics Pipeline – IP2 (Integrated Proteomics Applications). Tandem mass spectra were extracted from raw files using RawConverter^137^ and searched with ProLuCID^138^ against Uniprot rat database. The search space included all fully-tryptic and half-tryptic peptide candidates. Carbamidomethylation on cysteine was considered as static modifications. Phosphorylation was considered as a differential modification on STY. Data was searched with 50 ppm precursor ion tolerance and 600 ppm fragment ion tolerance. Identified proteins were filtered to using DTASelect^139^ and utilizing a target-decoy database search strategy to control the false discovery rate to 1% at the protein level^140^. For each sample, cells were pooled from 2-3 wells (technical replicates), 3 individual preps were analyzed (biological replicates).

### Behavioral testing

The visually evoked defensive behavior assay was performed according to our previously published protocol^102^ modified from^104^. The setup consists of a rectangular arena (17W X 40L X 20H cm) with a plastic shelter (11 cm in diameter, 5 cm height) placed in a corner. The shelter is identical to that used in the mouse home cages to allow for quicker familiarization and habituation to the testing environment. A computer monitor is mounted 40 cm above the arena floor, connected to a computer through which the looming stimulus is delivered. A video camera is placed above the cage to record mouse responses and locomotion for offline analysis. The test is administered over 3 consecutive days consisting of a habituation day (Day 0), and 2 consecutive testing days (Day 1, Day 2; Fig. 4M-N). During habituation, mice are placed in the testing arena one at a time, and allowed to explore for 13 min, without the looming stimulus played. On each testing day, mice are placed in the arena and subjected to 5 trials of the looming stimulus. The first stimulus is played after a minimum of 3 min of free exploration, with a minimum of 1 min interval between subsequent stimuli, during which time mice must engage in exploratory behavior. Mice spend up to 13 min in the arena on testing days, then are returned to home cages even if they did not receive 5 stimulus trials. Stimulus is played only if a mouse is outside the shelter and engaged in exploratory behavior. Day 2 is identical to Day 1, occurring ∼24 hrs later. Mice are returned to the vivarium between testing days.

### The looming stimulus

a 9 second video showing an expanding black disc (2-20 cm in diameter) on a white background is played to mimic a looming threat (file available from^104^; see Fig. 4N). The stimulus begins with the appearance of a black disc (2 cm) on the computer screen (∼3.5 s), which rapidly expands to 20 cm diameter (∼2 s) and remains fully expanded for ∼3.5 s. This stimulus has been thoroughly characterized in previous studies including our recently published work^102,104^, to elicit robust defensive responses in mice.

### Defensive behavioral scoring

three types of defensive responses are recorded during stimulus presentation, and manually scored by the experimenter either live during testing, or offline from recorded videos, as 1 – response, 0 – no response (i.e., mouse continues exploratory behavior or movement with no directed change due to stimulus): Freeze – a mouse’s snout and body are immobile for a minimum of 1 s; Escape – the mouse is moving towards and entering the shelter; Freeze+Escape – a period of immobility followed by movement and entering the shelter.

### Locomotion and arena localization analysis

was performed using DeepLabCut^141,142^ trained custom pose estimation model, which was applied to the video recordings to generate X-Y coordinates for each frame. The obtained coordinates were inputed to BehaviorDEPOT^143^ to calculate the velocities (computed using the Pythagorean Theorem: √[(dx/dt)² + (dy/dt)²]) and percent time spent in center vs periphery of the arena. Custom MATLAB and Python scripts were used to extract kinematic data from the entire recording and from specific frame ranges corresponding to the looming stimulus, respectively (Fig. 4, Fig. S5). For open field analysis (arena center vs periphery localization Fig. 4U), two regions of interest were drawn manually on the first frame of each video: an Arena ROI encompassing the full open field, and a Center ROI demarcating the central zone. For each ROI (Center, Periphery), total time spent was extracted for each animal to calculate percent of time spent in either arena location, and averaged.

### Exclusion criteria

mice that missed more than 3 stimuli (e.g. remaining inside the shelter/failure to explore) on either testing day were removed from the study.

### Statistical analysis

Data is presented as either mean ± s.e.m., median with range or quartiles, or percentages as indicated in each Figure legend. Individual datapoints represent data from each cell, mouse, or prep (e.g., neuronal culture prep or synaptosome prep) where applicable. Data is reported in the text as 2 or more numbers after the decimal point unrounded. Statistical analysis was done using GraphPad Prism (v9) or R software. Each dataset was tested for normality (with Shapiro-Wilks test) to ensure the correct statistical test is used. Multiple group comparisons were done using one-way analysis of variance (ANOVA) / mixed effects model with multiple comparison correction using Dunnett’s or the two-stage linear step-up procedure of Benjamini, Kriger and Yekutieli test for normally distributed data, or Kruskal–Wallis ANOVA for non-parametric data.

Two-way ANOVA was used for multivariate data (such as effects of GSK3β inhibitor and synaptogenic protein treatment on synapse development Figs. 2-4, S2-S5 as stated in each Figure legend) with multiple comparison correction by the two-stage linear step-up procedure of Benjamini, Kriger and Yekutieli. Pairwise comparisons were done by t-test (normal distribution) or Mann-Whitney rank sum test (non-normal distribution). Chi square or Fisher’s exact test was used to compare percentages of behavioral response types or responding mice (Figs. 4S, S5). Analysis was completed blind to treatment/ genotype when possible. Sample sizes were determined based on our previous work^13,39,102^ and similar published studies^29,83^ to achieve adequate statistical power (>80%, α=0.05) for detecting expected effect sizes (20-60%) while minimizing the number of animals used. Sample sizes, statistical tests used, and significance values are presented in each Figure and Figure legend. P Value ≤ 0.05 was considered statistically significant.

