## Supplemental document S1 for "Bidirectional Phosphorylation of GSK3β Differentially Regulates Astrocyte-mediated Active and Silent Synapse Formation"


This document contains 5 supplemental figures and figure legends.

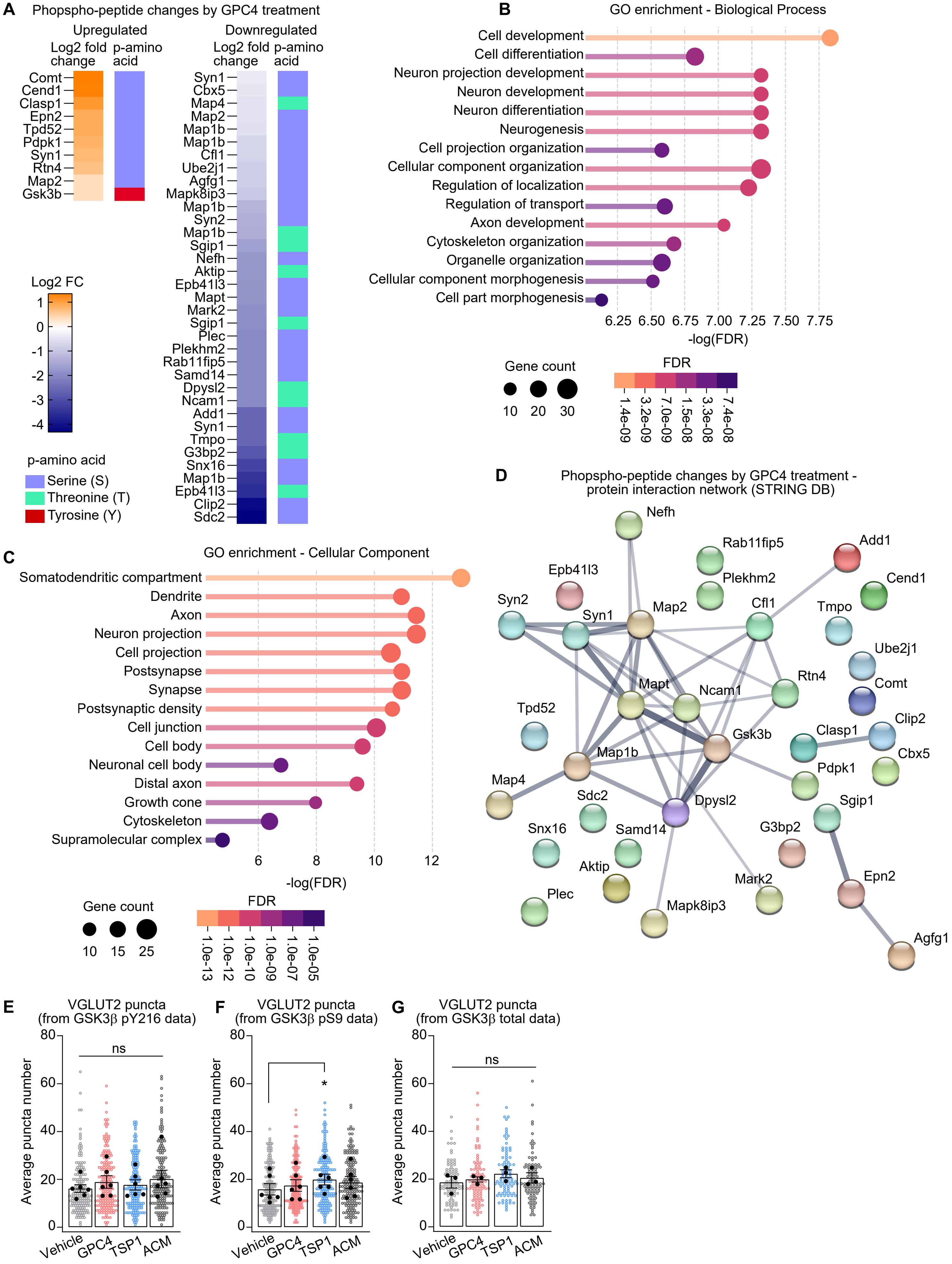

A
Phopspho-peptide changes by GPC4 treatment
Upregulated
Log2 fold change
p-amino acid
Comt
Cend1
Clasp1
Epn2
Tpd52
Pdpk1
Syn1
Rtn4
Map2
Gsk3b
Downregulated
Log2 fold change
p-amino acid
Syn1
Cbx5
Map4
Map2
Map1b
Map1b
Cfl1
Ube2j1
Agfg1
Mapk8ip3
Map1b
Syn2
Map1b
Sgip1
Nefh
Aktip
Epb41l3
Mapt
Mark2
Sgip1
Plec
Plekhm2
Rab11fip5
Samd14
Dpysl2
Ncam1
Add1
Syn1
Tmpo
G3bp2
Snx16
Map1b
Epb41l3
Clip2
Sdc2
Log2 FC
1
0
-1
-2
-3
-4
p-amino acid
Serine (S)
Threonine (T)
Tyrosine (Y)
B
GO enrichment - Biological Process
Cell development
Cell differentiation
Neuron projection development
Neuron development
Neuron differentiation
Neurogenesis
Cell projection organization
Cellular component organization
Regulation of localization
Regulation of transport
Axon development
Cytoskeleton organization
Organelle organization
Cellular component morphogenesis
Cell part morphogenesis
6.25 6.50 6.75 7.00 7.25 7.50 7.75
-log(FDR)
Gene count
10 20 30
FDR
1.4e-09
3.2e-09
7.0e-09
1.5e-08
3.3e-08
7.4e-08
C
GO enrichment - Cellular Component
Somatodendritic compartment
Dendrite
Axon
Neuron projection
Cell projection
Postsynapse
Synapse
Postsynaptic density
Cell junction
Cell body
Neuronal cell body
Distal axon
Growth cone
Cytoskeleton
Supramolecular complex
6 8 10 12
-log(FDR)
Gene count
10 15 25
FDR
1.0e-13
1.0e-12
1.0e-10
1.0e-09
1.0e-07
1.0e-05
D
Phopspho-peptide changes by GPC4 treatment - protein interaction network (STRING DB)
Nefh
Rab11fip5
Add1
Epb41l3
Plekhm2
Cend1
Syn2
Syn1
Map2
Cfl1
Tmpo
Ube2j1
Mapt
Ncam1
Rtn4
Comt
Tpd52
Gsk3b
Clasp1
Clip2
Map1b
Cbx5
Pdpk1
Map4
Sdc2
Dpysl2
Sgip1
Snx16
Samd14
G3bp2
Aktip
Mark2
Epn2
Plec
Mapk8ip3
Agfg1
E
VGLUT2 puncta (from GSK3β pY216 data)
Average puncta number
80
60
40
20
0
ns
Vehicle
GPC4
TSP1
ACM
F
VGLUT2 puncta (from GSK3β pS9 data)
Average puncta number
80
60
40
20
0
*
Vehicle
GPC4
TSP1
ACM
G
VGLUT2 puncta (from GSK3β total data)
Average puncta number
80
60
40
20
0
ns
Vehicle
GPC4
TSP1
ACM


Figure S1

**Figure S1. GSK3β pY216 is a candidate mediator of GPC4-induced synaptogenesis.** Related to Figure 1. **A.** Heatmaps of the 45 phosphopeptides (36 proteins) significantly up- (left) and down(right)-regulated ($P<0.05$ by t-test; $N=3$) by GPC4 treatment as labeled. For each panel, Log2 fold change heatmap is on the left, the color-coded phosphorylated amino acid on the right (serine – blue, threonine – green, tyrosine – red). **B-C.** Graphs of Gene ontology (GO) enrichment analysis using STRING DB for Biological Process (B) and Cellular Component (C) showing top 15 GO terms. Color of bar graph is -log(FDR), circle size is gene count. **D.** Protein interaction network (STRING DB) of the phosphoproteins altered by GPC4 treatment. **E-G.** Quantification of VGLUT2 puncta from experiments in Figure 1D-L co-labeled with GSK3β pY216 (E), pS9 (F), and total (G) under the treatment conditions as labeled. Presynaptic VGLUT2 levels are largely unaltered by treatment with astrocytic proteins. Graphs show mean ± s.e.m. Black circles are individual experiments (preps), colored circles are cells color-coded by treatment as labeled. Number of experiments (preps) (N) in E $N=6$, in F $N=6$, in G $N=3$. Statistical analysis by one-way ANOVA (Mixed-effects model) with multiple comparison correction by Dunnett’s. *$P<0.05$, ns denotes non-significant results ($P>0.05$).

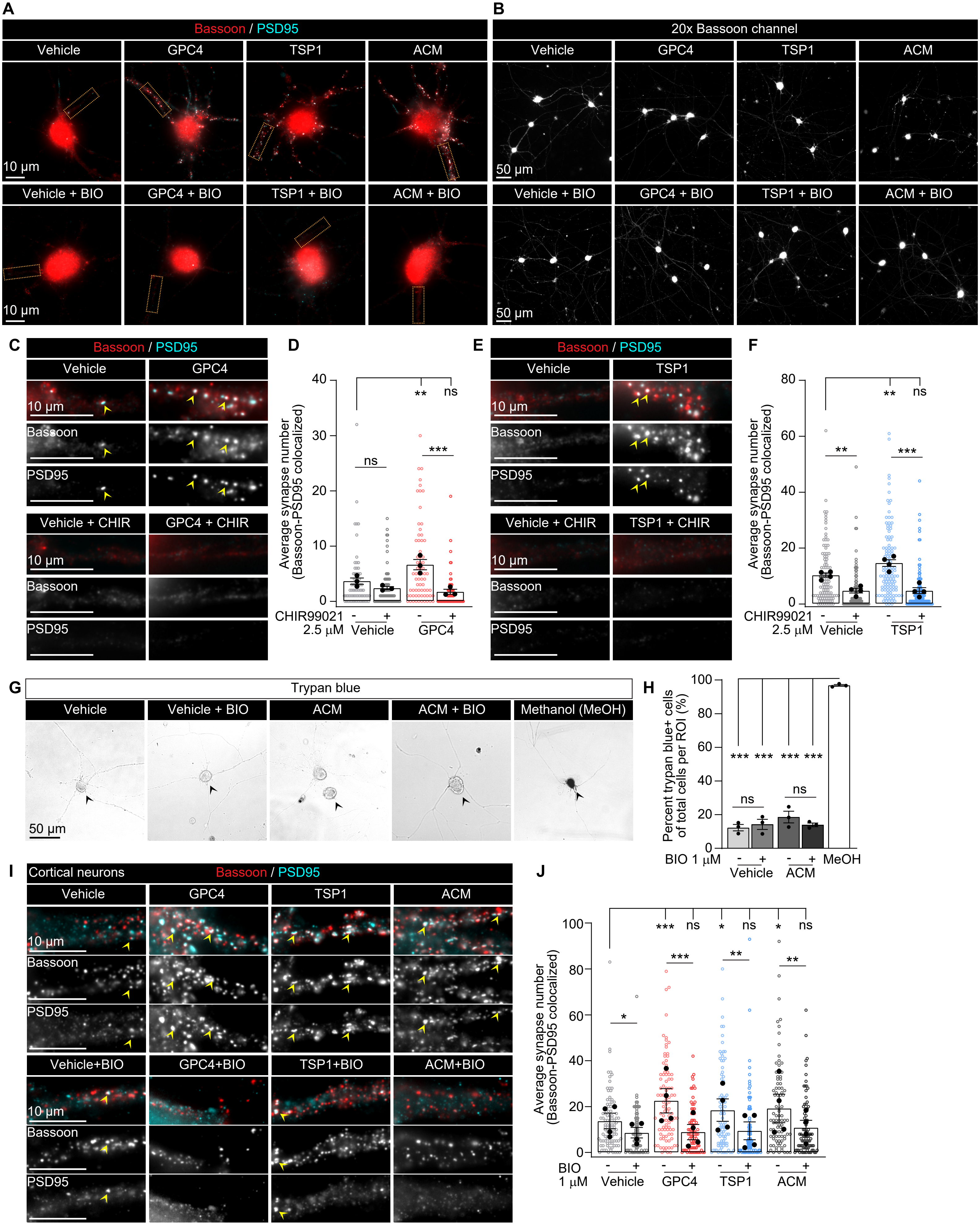

A
Bassoon / PSD95
Vehicle
GPC4
TSP1
ACM
10 µm
Vehicle + BIO
GPC4 + BIO
TSP1 + BIO
ACM + BIO
10 µm
B
20x Bassoon channel
Vehicle
GPC4
TSP1
ACM
50 µm
Vehicle + BIO
GPC4 + BIO
TSP1 + BIO
ACM + BIO
50 µm
C
Bassoon / PSD95
Vehicle
GPC4
10 µm
Bassoon
PSD95
Vehicle + CHIR
GPC4 + CHIR
10 µm
Bassoon
PSD95
D
Average synapse number
(Bassoon-PSD95 colocalized)
40
30
20
10
0
**
ns
ns
***
CHIR99021
2.5 µM
- + - +
Vehicle
GPC4
E
Bassoon / PSD95
Vehicle
TSP1
10 µm
Bassoon
PSD95
Vehicle + CHIR
TSP1 + CHIR
10 µm
Bassoon
PSD95
F
Average synapse number
(Bassoon-PSD95 colocalized)
80
60
40
20
0
**
ns
**
***
CHIR99021
2.5 µM
- + - +
Vehicle
TSP1
G
Trypan blue
Vehicle
Vehicle + BIO
ACM
ACM + BIO
Methanol (MeOH)
50 µm
H
Percent trypan blue+ cells
of total cells per ROI (%)
100
80
60
40
20
0
*** *** *** ***
ns
ns
BIO 1 µM
- + - +
Vehicle
ACM
MeOH
I
Cortical neurons
Bassoon / PSD95
Vehicle
GPC4
TSP1
ACM
10 µm
Bassoon
PSD95
Vehicle+BIO
GPC4+BIO
TSP1+BIO
ACM+BIO
10 µm
Bassoon
PSD95
J
Average synapse number
(Bassoon-PSD95 colocalized)
100
80
60
40
20
0
*** ns * ns * ns
*
***
**
**
BIO
1 µM
- + - + - + - +
Vehicle
GPC4
TSP1
ACM


Figure S2

**Figure S2. GSK3β activity is required for astrocyte-induced synaptogenesis in RGCs and cortical neurons without impacting neuronal viability.** Related to Figure 2. **A.** Example RGCs images (box process regions are shown and quantified in Figure 2C-D) labeled for Bassoon (red) and PSD95 (cyan) showing merged channels under the different treatment conditions as labeled. **B.** Example low power (20x) images of RGCs from treatment groups as in A, showing Basson grayscale channel to visualize soma and overall process outgrowth. GSK3β inhibition did not induce gross morphological changes in RGCs. **C-D.** GPC4-mediated synaptogenesis is blocked by another pharmacological GSK3β inhibitor CHIR99021 (2.5 μM). Example images of RGC processes labeled for presynaptic Bassoon (red) and postsynaptic PSD95 (cyan) (C), and quantification of average synapse numbers (Bassoon-PSD95 colocalized) in the different treatment groups as indicated (D) are shown. **E-F.** Same as C-D, but for TSP1-treated neurons. Merged images on top, individual channel grayscale images are below. **G-H.** GSK3β inhibition does not induce cell death in RGCs. Example brightfield images of RGCs under the different treatment conditions as labeled (G) and quantification of average percentage of trypan blue positive (dead) cells out of total cell number per ROI (H). Significantly higher number of dead cells (trypan blue positive) are observed in Methanol treated group. Black arrows mark example cells. **I-J.** GSK3β inhibition reduces astrocyte-mediated synaptogenesis in pure cortical neuronal cultures. Example images of neuronal processes labeled for Bassoon (red) and PSD95 (cyan) (I) and quantification of average synapse numbers (Bassoon-PSD95 colocalized) under the different treatment conditions as indicated, is shown. Merged images on top, individual grayscale channels are below. Yellow arrows mark example Bassoon, PSD95, or synaptic puncta (Bassoon-PSD95 colocalized). Graphs show mean ± s.e.m. Black circles are individual experiments (preps), in D, F, J colored circles are cells color-coded by treatment as labeled. Number of experiments (preps) (N) in D, H, J $N=3$, in F $N=4$. Scale bar = 10 μm in A, C, E, I; 50 μm in B, G. Statistical analysis by two-way ANOVA (D, F, J) examining the effects of inhibitor and astrocytic protein treatment or one-way ANOVA (H) with multiple comparison correction by the two-stage linear step-up procedure of Benjamini, Kriger and Yekutieli. *$P<0.05$, **$P<0.01$, ***$P<0.001$, ns denotes non-significant results ($P>0.05$).

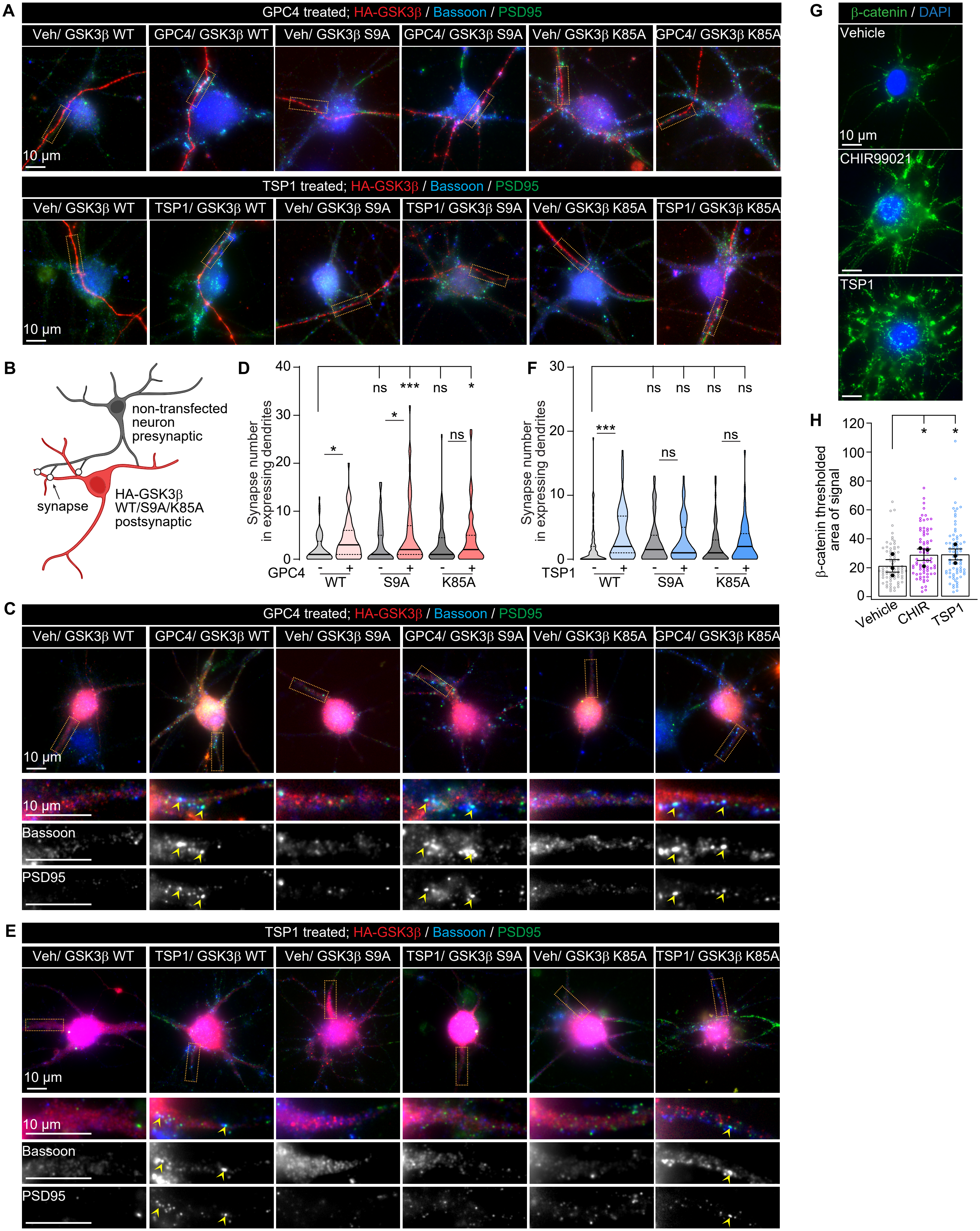

A
GPC4 treated; HA-GSK3β / Bassoon / PSD95
Veh/ GSK3β WT
GPC4/ GSK3β WT
Veh/ GSK3β S9A
GPC4/ GSK3β S9A
Veh/ GSK3β K85A
GPC4/ GSK3β K85A
10 μm
TSP1 treated; HA-GSK3β / Bassoon / PSD95
Veh/ GSK3β WT
TSP1/ GSK3β WT
Veh/ GSK3β S9A
TSP1/ GSK3β S9A
Veh/ GSK3β K85A
TSP1/ GSK3β K85A
10 μm
B
non-transfected neuron presynaptic
synapse
HA-GSK3β WT/S9A/K85A postsynaptic
D
Synapse number in expressing dendrites
40
30
20
10
0
ns
***
ns
*
*
*
ns
GPC4 - + - + - +
WT
S9A
K85A
F
Synapse number in expressing dendrites
30
20
10
0
ns
ns
ns
ns
***
ns
ns
TSP1 - + - + - +
WT
S9A
K85A
C
GPC4 treated; HA-GSK3β / Bassoon / PSD95
Veh/ GSK3β WT
GPC4/ GSK3β WT
Veh/ GSK3β S9A
GPC4/ GSK3β S9A
Veh/ GSK3β K85A
GPC4/ GSK3β K85A
10 μm
10 μm
Bassoon
PSD95
E
TSP1 treated; HA-GSK3β / Bassoon / PSD95
Veh/ GSK3β WT
TSP1/ GSK3β WT
Veh/ GSK3β S9A
TSP1/ GSK3β S9A
Veh/ GSK3β K85A
TSP1/ GSK3β K85A
10 μm
10 μm
Bassoon
PSD95
G
β-catenin / DAPI
Vehicle
10 μm
CHIR99021
TSP1
H
β-catenin thresholded area of signal
120
100
80
60
40
20
0
*
*
Vehicle
CHIR
TSP1


Figure S3

**Figure S3. GSK3β activity is differentially required in axonal vs dendritic compartments for GPC4 and TSP1-induced synaptogenesis.** Related to Figure 2. **A.** Example images of RGC soma and processes (box process regions are shown and quantified in Figure 2H-K) labeled for the different HA-GSK3β plasmids (red), Bassoon (blue) and PSD95 (green) in experiments with GPC4 (top panel), and TSP1 treatment (bottom panel). **B-E.** Manipulation of postsynaptic GSK3β activity differentially regulates GPC4 and TSP1-mediated synapses. **B.** Schematic of experimental setup. Analysis of synaptic contacts formed between non-expressing (native) axons and dendrites expressing each of the different HA-GSK3β plasmids (WT, S9A, K85A). **C.** Example images of RGCs labeled for HA-tagged GSK3β plasmids (red), Bassoon (blue), and PSD95 (green). Merged whole cell images on top, zoomed-in process regions from box, merged and single channel grayscale images are below. **D.** Quantification of C, showing synapse numbers (Bassoon-PSD95 colocalized) within expressing dendrites in response to GPC4 or Vehicle treatment. GPC4 treatment significantly increased synapse number compared Vehicle-treated GSK3β WT-expressing control. **E-F.** Same as C-D, but for TSP1-treated neurons. TSP1-mediated synaptogenesis is blocked when postsynaptic neurons express the constitutively inactive GSK3β S9A mutant. Yellow arrows mark examples of Bassoon, PSD95, or synaptic puncta (Bassoon-PSD95 colocalized) localized within the HA-positive dendrite. **G-H.** Example images (G) of RGCs labeled for β-catenin (green) and DAPI to label nuclei (blue) under the different treatment conditions and quantification (H) of thresholded area β-catenin signal are shown. TSP1 treatment induces increase in β-catenin signal similarly to the GSK3β inhibitor CHIR99021 (2.5 μM). Violin plots in D, F show median with 25-75 quartiles, graph in H shows mean ± s.e.m. Black circles are individual experiments (preps), colored circles are cells color-coded by treatment as labeled. Number of experiments (N) in D, F $N=57-65$ (D), $N=52-84$ (F) cells/group across 5-6 preps, in H $N=3$ experiments (preps). Statistical analysis by two-way ANOVA (D, F) examining the effects of inhibitor and astrocytic protein treatment or one-way ANOVA (Mixed-effects model, H) with multiple comparison correction by the two-stage linear step-up procedure of Benjamini, Kriger and Yekutieli. *$P<0.05$, ***$P<0.001$, ns denotes non-significant results ($P>0.05$).

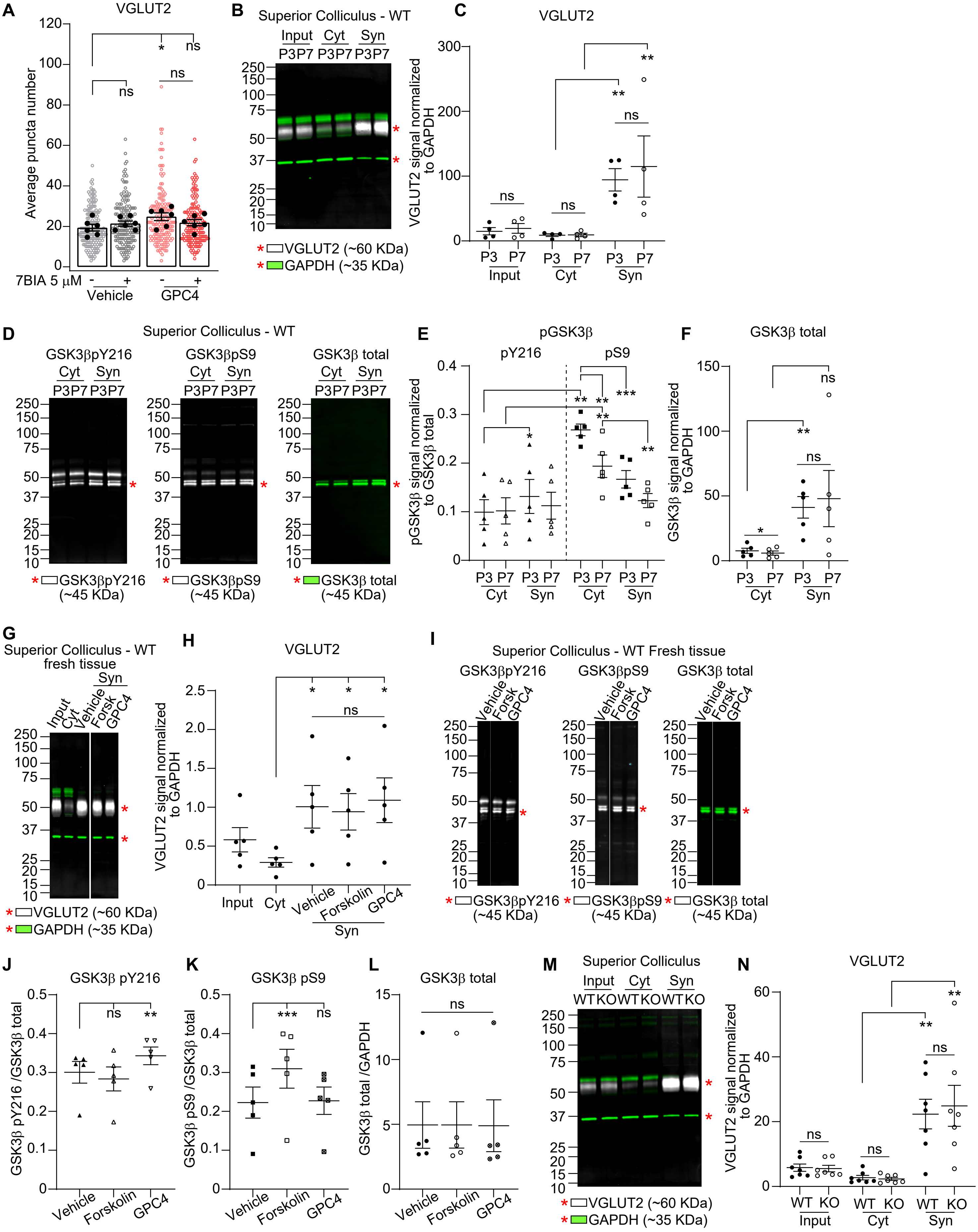

A
VGLUT2
Average puncta number
120
100
80
60
40
20
0
*
ns
ns
ns
7BIA 5 μM
- + - +
Vehicle
GPC4

B
Superior Colliculus - WT
Input Cyt Syn
P3 P7 P3 P7 P3 P7
250
150
100
75
50
37
25
20
15
10
*
*
* VGLUT2 (~60 KDa)
* GAPDH (~35 KDa)

C
VGLUT2
VGLUT2 signal normalized to GAPDH
300
200
100
0
ns
ns
**
ns
**
P3 P7 P3 P7 P3 P7
Input Cyt Syn

D
Superior Colliculus - WT
GSK3βpY216
Cyt Syn
P3 P7 P3 P7
250
150
100
75
50
37
25
20
15
10
*
* GSK3βpY216 (~45 KDa)
GSK3βpS9
Cyt Syn
P3 P7 P3 P7
250
150
100
75
50
37
25
20
15
10
*
* GSK3βpS9 (~45 KDa)
GSK3β total
Cyt Syn
P3 P7 P3 P7
250
150
100
75
50
37
25
20
15
10
*
* GSK3β total (~45 KDa)

E
pGSK3β
pY216
pS9
pGSK3β signal normalized to GSK3β total
0.4
0.3
0.2
0.1
0
*
**
**
**
***
**
P3 P7 P3 P7 P3 P7 P3 P7
Cyt Syn Cyt Syn

F
GSK3β total
GSK3β signal normalized to GAPDH
150
100
50
0
*
**
ns
ns
P3 P7 P3 P7
Cyt Syn

G
Superior Colliculus - WT fresh tissue
Syn
Input
Cyt
Vehicle
Forsk
GPC4
250
150
100
75
50
37
25
20
15
10
*
*
* VGLUT2 (~60 KDa)
* GAPDH (~35 KDa)

H
VGLUT2
VGLUT2 signal normalized to GAPDH
2.5
2.0
1.5
1.0
0.5
0
*
*
*
ns
Input
Cyt
Vehicle
Forskolin
GPC4
Syn

I
Superior Colliculus - WT Fresh tissue
GSK3βpY216
Vehicle
Forsk
GPC4
250
150
100
75
50
37
25
20
15
10
*
* GSK3βpY216 (~45 KDa)
GSK3βpS9
Vehicle
Forsk
GPC4
250
150
100
75
50
37
25
20
15
10
*
* GSK3βpS9 (~45 KDa)
GSK3β total
Vehicle
Forsk
GPC4
250
150
100
75
50
37
25
20
15
10
*
* GSK3β total (~45 KDa)

J
GSK3β pY216
GSK3β pY216 /GSK3β total
0.5
0.4
0.3
0.2
0.1
0
ns
**
Vehicle
Forskolin
GPC4

K
GSK3β pS9
GSK3β pS9 /GSK3β total
0.5
0.4
0.3
0.2
0.1
0
***
ns
Vehicle
Forskolin
GPC4

L
GSK3β total
GSK3β total /GAPDH
15
10
5
0
ns
Vehicle
Forskolin
GPC4

M
Superior Colliculus
Input Cyt Syn
WT KO WT KO WT KO
250
150
100
75
50
37
25
20
15
10
*
*
* VGLUT2 (~60 KDa)
* GAPDH (~35 KDa)

N
VGLUT2
VGLUT2 signal normalized to GAPDH
60
40
20
0
ns
ns
**
ns
**
WT KO WT KO WT KO
Input Cyt Syn


Figure S4

**Figure S4. *In vivo* alterations in GSK3β pY216 levels across early development and in GPC4 KO mice.** Related to Figure 4. **A.** Quantification of VGLUT2 signal from Figure 3A showing average puncta number under the treatment conditions as labeled. Inhibition of RPTPδ does not affect VGLUT2 puncta number. **B-C.** Validation of synaptic compartment enrichment in superior colliculus (SC) synaptosomes isolated from P3 and P7 WT mice. **B.** Example WB of VGLUT2 (white, ~60KDa) and GAPDH loading control (green, ~35 KDa) bands, marked with red asterisks, in each cellular compartment and age as labeled. **C.** Quantification of B, VGLUT2 signal normalized to GAPDH is significantly higher in synaptosomal (Syn) fraction than input or cytosolic (Cyt) fractions at both ages. **D-F.** Differential levels of GSK3β phosphorylation states in distinct neuronal compartments in P3 and P7 WT SC. **D.** Example WB of GSK3β pY216 (white, left), GSK3β pS9 (white, middle), and GSK3β total (green, right) bands (~45 KDa, marked with red asterisks) in cytosolic (Cyt) and synaptosome (Syn) fractions at each age as labeled. **E**. Quantification of D, GSK3β pY216 (left) and pS9 (right) normalized to GSK3β total, separated by a dotted line. GSK3β pS9 is present at higher levels in the cytosol (Cyt) than in the synaptic compartment (Syn) and higher than GSK3β pY216 in either compartment at P3. **F.** Quantification of D, GSK3β total signal normalized to GAPDH is enriched in synaptosomes over the cytosol at both ages. **G-L.** Treatment of *ex vivo* live synaptosomes with GPC4 increases GSK3β pY216 levels, consistent with RGC experiments. **G.** Example WB validation of synaptic compartment enrichment in synaptosomes (Syn) over input and cytosol (Cyt), isolated from fresh SC tissue of P3-4 WT mice, showing VGLUT2 (white, ~60KDa) and GAPDH (green, ~35 KDa) bands, marked with red asterisks. Upon isolation, synaptosomal fraction was divided into 3 groups of equal volume for treatment (Vehicle, Forskolin, GPC4) and further analysis. **H.** Quantification of G, VGLUT2 signal normalized to GAPDH is enriched in synaptosome fraction (Syn) over cytosol (Cyt) similarly in all treatment groups. **I.** Example WB of synaptosomal GSK3β pY216 (white, left), GSK3β pS9 (white, middle), and GSK3β total (green, right) bands (~45KDa), marked with red asterisks, in the treatment groups as labeled. **J-L.** Quantification of I, showing GSK3β pY216 (J) and GSK3β pS9 (K) normalized to GSK3β total, and GSK3β total (L) normalized to GAPDH. GSK3β pY216 signal is increased in GPC4-treated group, while GSK3β pS9 signal is increased in Forskolin-treated group, with no change in GSK3β total by either treatment. **M-N.** Validation of synaptic compartment enrichment in synaptosomes isolated from P7 WT and GPC4 KO mice SC. See also Figure 4I-L. **M.** Example WB of VGLUT2 (white, ~60KDa) and GAPDH (green, ~35 KDa) bands, marked with red asterisks in each cell compartment and genotype as labeled. **N.** Quantification of M, VGLUT2 signal normalized to GAPDH is enriched in synaptosome (Syn) fraction over cytosol (Cyt) similarly in both genotypes. Graphs show mean ± s.e.m. Data points are individual experiments (preps). Number of preps per age/ genotype (N) in C $N=4$, in E-F, H, J-L $N=5$, in N $N=7$. Statistical analysis by one-way ANOVA (or Mixed-effects model) with multiple comparison correction by the two-stage linear step-up procedure of Benjamini, Kriger and Yekutieli. *$P<0.05$, **$P<0.01$, ***$P<0.001$, or on graph, ns denotes non-significant results ($P>0.05$).

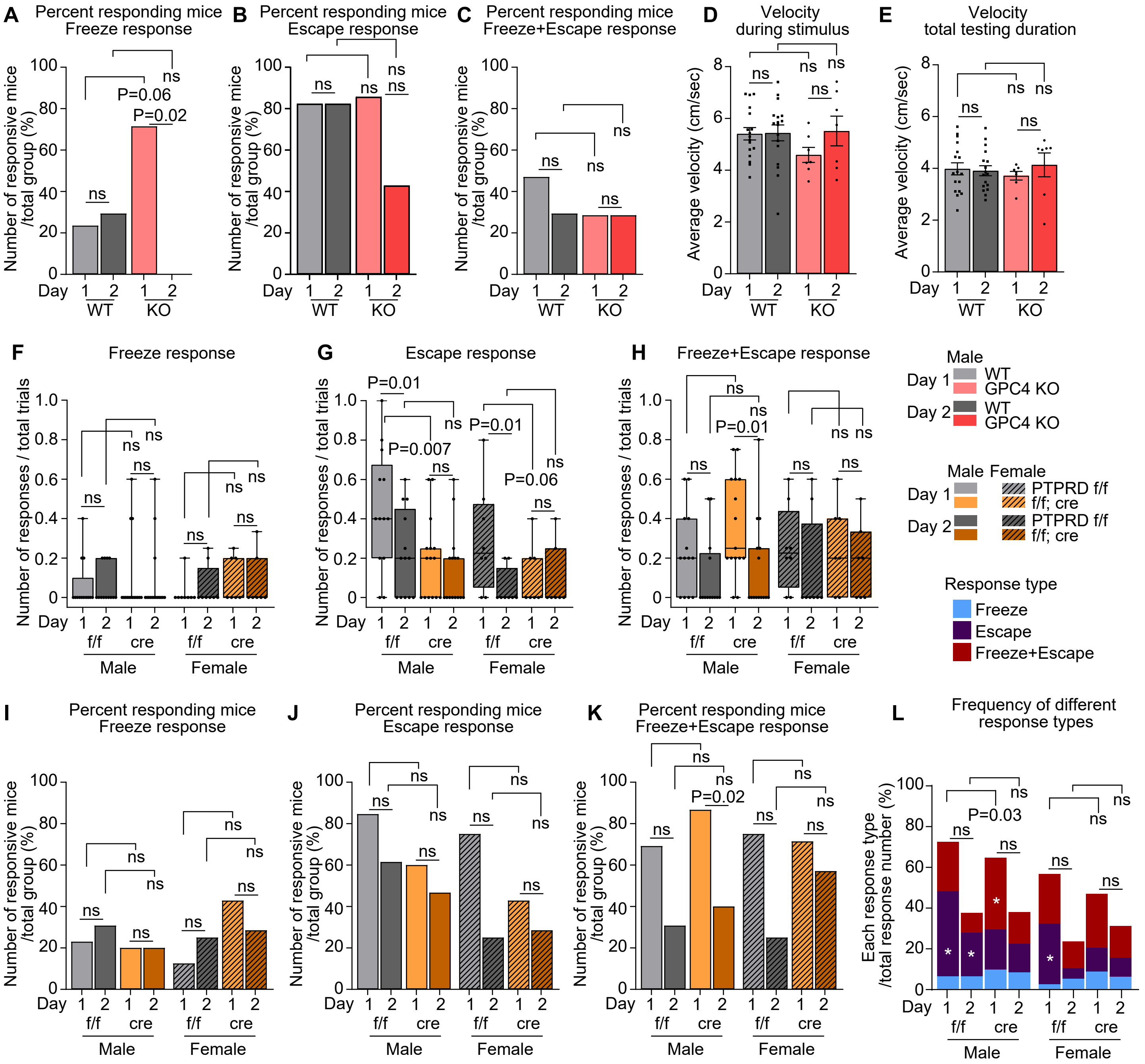

A
Percent responding mice
Freeze response
Number of responsive mice /total group (%)
0 20 40 60 80 100
ns
P=0.06
P=0.02
ns
Day 1 2 1 2
WT KO

B
Percent responding mice
Escape response
Number of responsive mice /total group (%)
0 20 40 60 80 100
ns
ns
ns
ns
Day 1 2 1 2
WT KO

C
Percent responding mice
Freeze+Escape response
Number of responsive mice /total group (%)
0 20 40 60 80 100
ns
ns
ns
ns
Day 1 2 1 2
WT KO

D
Velocity
during stimulus
Average velocity (cm/sec)
0 2 4 6 8
ns
ns
ns
ns
Day 1 2 1 2
WT KO

E
Velocity
total testing duration
Average velocity (cm/sec)
0 2 4 6 8
ns
ns
ns
ns
Day 1 2 1 2
WT KO

F
Freeze response
Number of responses / total trials
0 0.2 0.4 0.6 0.8 1.0
ns
ns
ns
ns
ns
ns
ns
ns
Day 1 2 1 2 1 2 1 2
f/f cre f/f cre
Male Female

G
Escape response
Number of responses / total trials
0 0.2 0.4 0.6 0.8 1.0
P=0.01
P=0.007
ns
ns
P=0.01
P=0.06
ns
ns
Day 1 2 1 2 1 2 1 2
f/f cre f/f cre
Male Female

H
Freeze+Escape response
Number of responses / total trials
0 0.2 0.4 0.6 0.8 1.0
ns
ns
ns
P=0.01
ns
ns
ns
ns
Day 1 2 1 2 1 2 1 2
f/f cre f/f cre
Male Female

Male
Day 1 WT
GPC4 KO
Day 2 WT
GPC4 KO

Male Female
Day 1 PTPRD f/f
f/f; cre
Day 2 PTPRD f/f
f/f; cre

Response type
Freeze
Escape
Freeze+Escape

I
Percent responding mice
Freeze response
Number of responsive mice /total group (%)
0 20 40 60 80 100
ns
ns
ns
ns
ns
ns
ns
ns
Day 1 2 1 2 1 2 1 2
f/f cre f/f cre
Male Female

J
Percent responding mice
Escape response
Number of responsive mice /total group (%)
0 20 40 60 80 100
ns
ns
ns
ns
ns
ns
ns
ns
Day 1 2 1 2 1 2 1 2
f/f cre f/f cre
Male Female

K
Percent responding mice
Freeze+Escape response
Number of responsive mice /total group (%)
0 20 40 60 80 100
ns
ns
ns
P=0.02
ns
ns
ns
ns
Day 1 2 1 2 1 2 1 2
f/f cre f/f cre
Male Female

L
Frequency of different
response types
Each response type /total response number (%)
0 20 40 60 80 100
ns
P=0.03
ns
ns
ns
ns
ns
ns
* * * *
Day 1 2 1 2 1 2 1 2
f/f cre f/f cre
Male Female


Figure S5

**Figure S5. Visual-threat behavioral responses are disrupted in mice lacking GPC4 and retinal RPTPδ.** Related to Figure 4. **A-C.** Number of responding mice for each behavior type represented as percentage of responders to at least one trial per day out of total group number. Percent responders by Freeze (A) is higher in GPC4 KO group compared to WT on Day 1, and is significantly reduced on Day 2, while percent responders by Escape (B) and Freeze+Escape (C) are similar across genotypes and testing days. **D-E.** Velocity averaged across the 9 seconds of the stimulus (D) or the entire daily testing duration (up to 13 minutes; E) shows similar locomotion for both genotypes and testing days. **F-L.** Disrupted behavioral responses to the visual looming threat in RPTPδ cKO (PTPRD f/f;cre) mice at P30. See also Figure 4M-O. **F-H.** Average Freeze (F), Escape (G), and Freeze+Escape (H) responses per testing day, sex, and genotype as labeled are shown. PTPRD f/f;cre mice of both sexes exhibit reduced Escape responses (G) but similar Freeze (F) and Freeze+Escape (H) responses compared to WT (PTPRD f/f) controls. Reduced responses on Day2 (statistically significant for PTPRD f/f male and female Escape responses, and PTPRD f/f;cre male Freeze+Escape responses) indicate behavioral adaptation. Graphs show box with range, line is median, black circles are average responses of individual mice. **I-K.** Number of responding mice from RPTPδ cKO line for each behavior type represented as percentage of responders to at least one trial per day out of total group number. Percent responders are similar across genotypes, sex, and testing days, with several response types showing decreased percent responders (Escape response f/f females, Freeze+Escape f/f and f/f;cre males, and f/f females). **L.** Frequency of different response types represented as percentage of each response type out of total number of responses per day in each genotype and sex as labeled. Escape is the most frequent response in WT (PTPRD f/f) male and female mice on Day 1, while Freeze+Escape is the most frequent response in cKO male group. Number of mice (N) in A-E WT=17, GPC4 KO=7, in F-L PTPRD f/f male (N) N=13, female (F) N=7; PTPRD f/f;cre M N=15, F N=7. In A-C, I-K statistical analysis by Fisher’s exat test with Monte Carlo simulation, P on graphs. In D, E, F-H statistical analysis by two-way-ANOVA with multiple comparison correction by the two-stage linear step-up procedure of Benjamini, Kriger and Yekutieli examining the effects of testing day and genotype; P on graph. In L, statistical analysis by chi-square goodness of fit test. Asterisks within columns represents significant difference between response type proportions within each group ($P<0.05$), P on graphs shows comparisons between genotypes/ testing days. ns denotes non-significant results ($P>0.05$).
